# Plasticity in Musical Beat Processing Driven by Body Movement and Culture

**DOI:** 10.64898/2026.12.03.771026

**Authors:** Emmanuel Coulon, Ségolène M. R. Guérin, Tomas Lenc, Rainer Polak, Peter E. Keller, Sylvie Nozaradan

## Abstract

Music is a ubiquitous collective practice across human cultures, often involving coordinated behaviour that relies on an internal regular timing template (i.e., metre). However, the extent to which this internal template is driven by predetermined neural mechanisms – such as a universal binary bias – or is shaped by learning and plasticity remains heavily debated. Here, we recorded separately electroencephalography (EEG) and hand-clapping to a rhythm derived from West/Central African music repertoires, across individuals with specific cultural background from West/Central Africa and Western Europe. These measurements were collected both before and after a body movement session where participants were asked to step and clap along with the rhythm, following a specific cued metre (three- vs. four-beat metre). At baseline, European-enculturated participants showed a trend towards three-beat metrical interpretation, whereas African-enculturated participants showed a more balanced distribution between metrical interpretations. Additionally, while body movement did not enhance behavioural metre-related responses in the European group, behavioural responses from African participants showed greater propensity in learning their less culturally congruent metrical interpretation (although these effects were not found in neural responses). These findings highlight the role of cultural experience in both preferred metrical interpretations and in the propensity to learn alternative metrical structures.

**Foreword:** This study is part of a larger programmatic registered report aiming to capture direct neuroscientific evidence for the shaping of auditory information by the pace of previous movements with a cross-cultural perspective (Stage 1; Guérin et al., 2024). Specifically, West/Central African- and European-enculturated individuals were tested in two distinct studies to demonstrate culture-driven neural plasticity in rhythm processing in humans. Each study was intended to test a set of specific intra-cultural hypotheses, and the two datasets were also combined to examine a series of cross-cultural hypotheses. The hypotheses tested in the African-enculturated participant group were reported in a previous study (Stage 2 #1 of the programmatic registered report; Guérin et al., 2026). The present study (Stage 2 #2) reports findings from the European-enculturated participant group, as well as the planned cross-cultural comparisons between the two participant groups.

## Introduction

Listening to music powerfully compels humans to move their body in time with the musical rhythm and with each other (Grahn & Brett, 2007; Janata et al., 2012; Madison, 2006). The production of body movement with rhythmic inputs is generally assumed to rely on an internal time reference often called the *metre*, which refers to a nested set of felt pulsations (Cohn, 2020; Honing and Bouwer, 2019; London, 2012; Polak, 2021; of note, in the current study, ‘metre’ is used as a comprehensive term with no explicit specification about the number of pulse layers, thus minimising underlying assumptions). Crucially, the internal representation of a metre is not fully driven by the acoustic properties of the rhythmic stimulus. Instead, perception of a metre in music can be seen as a perceptual categorisation process, whereby rhythmic sensory inputs are associated with internal representations of specific metres in a many-to-one manner (Iversen et al., 2009; Repp, 2010; Schaefer et al., 2011). In other words, physically different rhythmic stimuli can lead to the same perceived metre. Conversely, the same rhythmic input can lead to the perception of different metres (e.g., a six-event rhythm divided in two groups of three events, or in three groups of two events; Desain & Honing, 2003; Locke, 1982).

The particular metre elicited by an external rhythmic stimulus seems to be determined by various factors operating on a short timescale, for example body movement performed concurrently with the stimulus and following a certain metre (Phillips-Silver & Trainor, 2005, 2007, 2008; Su & Poppel, 2012; Trainor et al., 2009). Specifically, over the past decades, a number of theoretical models have proposed that prior and concurrent motor production plays an important role in metre perception (e.g., predictive-coding theory of music, neural resonance theory, active sensing, action simulation for auditory perception; Large et al., 2015; Morillon et al., 2019; Patel & Iversen, 2014; Proksch et al., 2020; Vuust et al., 2018).

In addition to recent sensory-motor experiences, associations between a given rhythmic input and a particular internal metre can develop over lifetime, driven by long-term culture-specific experience (including experience with a musical tradition; Cameron et al., 2015; Hannon & Trehub, 2005; Jacoby & McDermott, 2017; Polak et al., 2018). Along this line, a recent wave of computational work has started to integrate culture-specific factors into the theoretical models of rhythm and metre perception, thus accounting for the wide cultural diversity of musical experience (Kaplan et al., 2022; Tichko & Large, 2019; van der Weij et al., 2017). While differing in their biological plausibility and the level of description, these computational models aim to explain how prolonged exposure to a musical material characteristic for a given culture or musical tradition may elicit plastic changes in the system, and how these changes would subsequently shape processing of rhythmic inputs.

Previous studies have reported an effect of body movement on subsequent internal representation of rhythm, but most of these studies employed behavioural measures that represent an indirect approach to capturing the internal representation of metre induced by a rhythm (e.g., Phillips-Silver & Trainor, 2005, 2007, 2008; Su & Poppel, 2012; Trainor et al., 2009). To our knowledge, only one neuroimaging study investigated neural responses to rhythmic input after executing intentional whole-body movements. Using electroencephalography (EEG), the authors provided first evidence for the effect of movement on subsequent brain processing of rhythm, with enhanced neural activity at the frequencies specifically related to the metre to which participants had moved (Chemin et al., 2014). However, this work focused exclusively on Western individuals, limiting the generalisability of the findings with respect to the cultural diversity in rhythm processing.

In the same way, all the previous empirical evidence available so far on cultural variations in rhythm processing was gathered exclusively through behavioural approaches (Hannon & Trehub, 2005; Jacoby & McDermott, 2017). For example, individuals have shown better tapping performance to rhythms derived from familiar musical traditions (Cameron et al., 2015; Toiviainen & Eerola, 2003). Notwithstanding the high relevance of this behavioural work, the brain processes underlying the outstanding plasticity of rhythm processing specific to humans remain largely unknown.

The aim of the current study (Stage 2 #2 of the programmatic registered report; Guérin et al., 2024) is to take an important step forward in this endeavour by providing direct behavioural and neuroscientific evidence on how short-term prior experience of rhythmic body movements, together with long-term cultural background, shapes the subsequent internal representation of rhythm. Specifically, a European-enculturated sample of non-musician individuals (referred to as European-enculturated participants hereafter) will be tested using the exact same experimental protocol used in Guérin et al. (2026; Stage 2 #1 of the programmatic registered report). Their neural and behavioural responses to a context-free version of a rhythm derived from West/Central African musical traditions will be analysed to test a set of intra-cultural hypotheses, but will also be compared with those of West/Central African-enculturated participants (referred to as African-enculturated participants hereafter) as collected in Stage 2 #1 to test a set of cross-cultural hypotheses.

### Research Hypothesis

One group of European-enculturated individuals participated in a ∼15-min body-movement session consisting of stepping and clapping to a rhythm in synchrony with an overlaid drum sound indicating a three-beat metrical interpretation of the rhythm. Another group of European-enculturated individuals engaged in the same protocol but following a four-beat metrical interpretation of the same rhythm. The rhythmic input consisted in a context-free version of a rhythmic pattern spanning 12 elements often used in musical traditions from West to Central Africa and Cuba (Agawu, 2006; Kubik, 2010; Poole, 2018), and frequently referred to as Bembé, 12/8 bell/clave pattern, or standard timeline. Specifically, this rhythmic pattern serves a key role at indicating the temporal reference in African (and African derived) music (Agawu, 2006; Kubik, 2010; Locke, 1982; Poole, 2018; Toussaint, 2003). While empirical evidence is still lacking, ethnomusicologist work suggests that a widespread metric mode among populations enculturated in West and Central African musical environments is to experience 12-element rhythmic patterns as suggesting a four-beat metre (Agawu, 2006; Locke, 1982; Poole, 2018). This mode is relatively less prominent in populations enculturated with Euro-American popular or art music traditions. By contrast, individuals with such backgrounds often carry metric modes that would map the same 12-element rhythms to a three-beat metres (Blacking, 1967).

The neural activity of participants was recorded using EEG while they stayed still and listen to the same rhythmic input in two sessions directly preceding and following the body-movement session. At the end of each EEG session, participants were asked to clap along with the rhythm as an ecological index of behavioural entrainment to the perceived metre (Rose et al., 2021). A frequency-tagging approach was used to measure the relative prominence of the periodicity corresponding to the perceived metre in the signal of interest (i.e., acoustic input, EEG response elicited by the acoustic input, clapping movement to the acoustic input; Lenc et al., 2020, 2022). Over the past 10 years, this approach has proven to be useful in objectively measuring the input–output transformation performed by the brain, and how this transformation might relate to metre perception (Nozaradan et al., 2017; Lenc et al., 2023; Nave et al., 2022; Stupacher et al., 2016). Here, we predicted that an enhanced representation of the metre will be observed in the post-movement neural and behavioural responses to the rhythmic input. This enhancement was expected to be selective to the metre conveyed by prior movement and magnified for the metre predominant in the participant’s culture.

We hypothesised that metre frequencies (i.e., three-beat frequencies in the three-beat condition, and four-beat frequencies in the four-beat condition; see Methods) will be enhanced after vs. before the movement session, both at the neural (*H*_3a_, see Table 1) and the behavioural level (*H*_4a_), exactly as expected in the first Stage 2 (Guérin et al., 2026). This session effect (pre- vs. post-movement) would confirm that short-term multimodal experience with a specific metre as induced by active, intentional movement shapes subsequent internal representation of an auditory rhythm, possibly through perceptual learning (Cannon, 2021; Pearce, 2018). As an alternative, an absence of effect would indicate that (a) the metrical interpretation was already strongly associated with this rhythmic pattern before the body-movement session, possibly driven by a mix of biological and cultural factors (see Kaplan et al., 2022; van der Weij et al., 2017); or (b) the movement session did not provide a sufficient combination of cues (e.g., auditory, vestibular, tactile) to subsequently stabilise a metrical interpretation in such a short period of time. However, we expected this pre- vs. post-movement effect to be magnified in the three-beat condition for European-enculturated individuals (i.e., the opposite of what is expected in African-enculturated participants), again for both the neural (*H*_3b_) and behavioural measures (*H*_4b_).

**Table 1.**
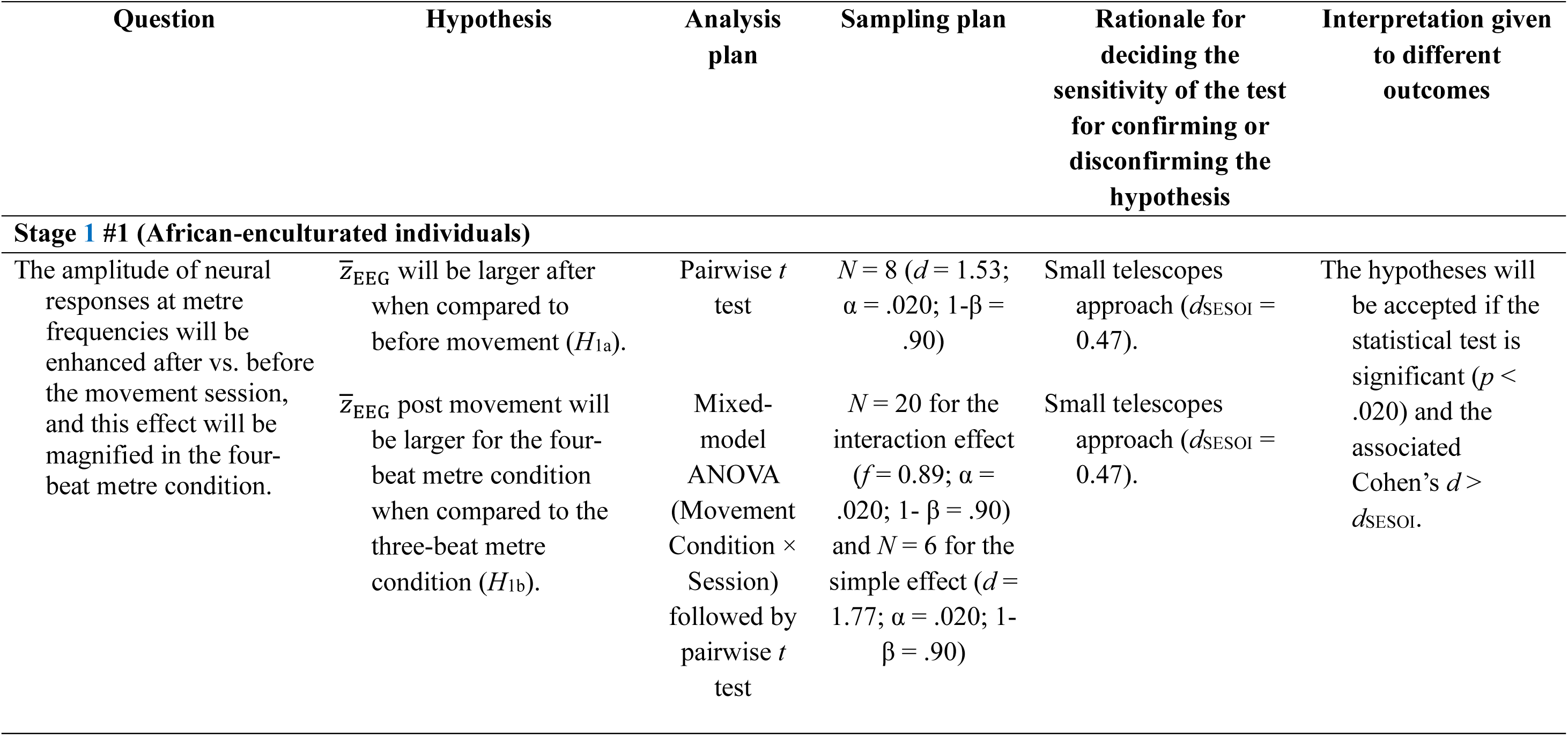
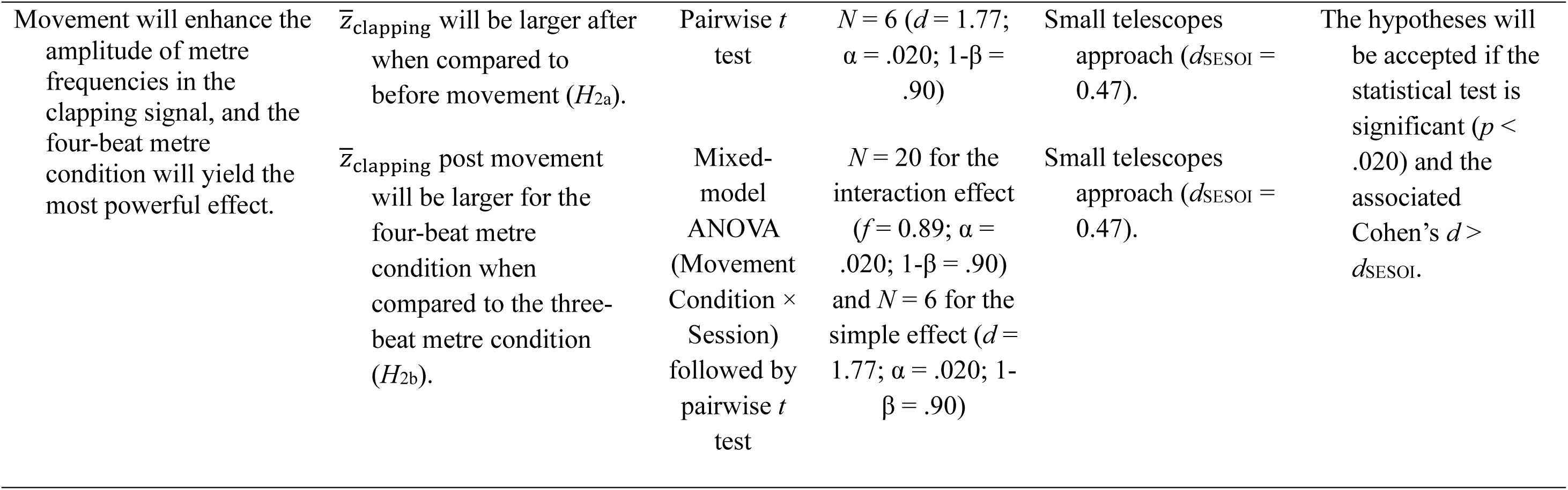
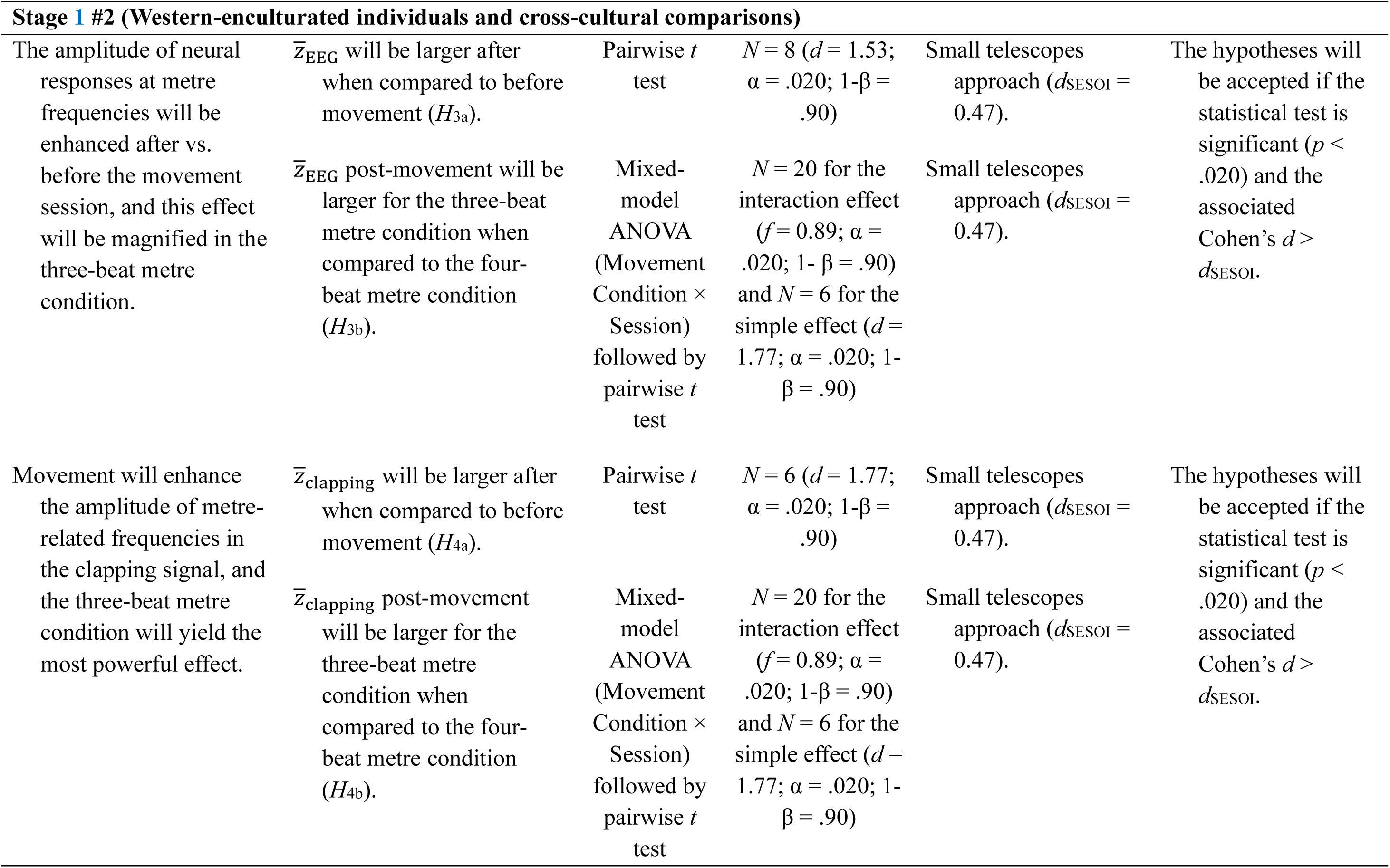
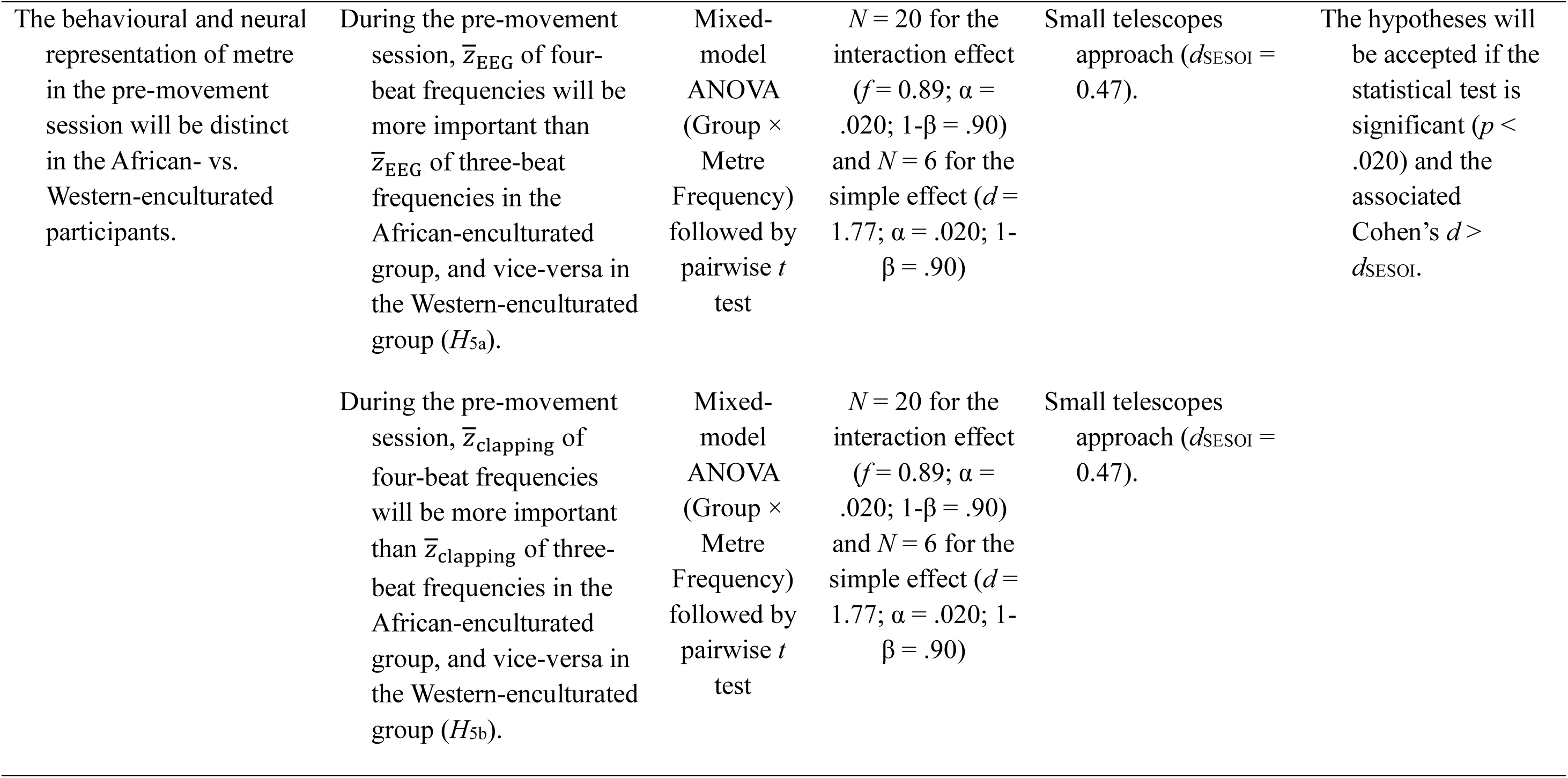
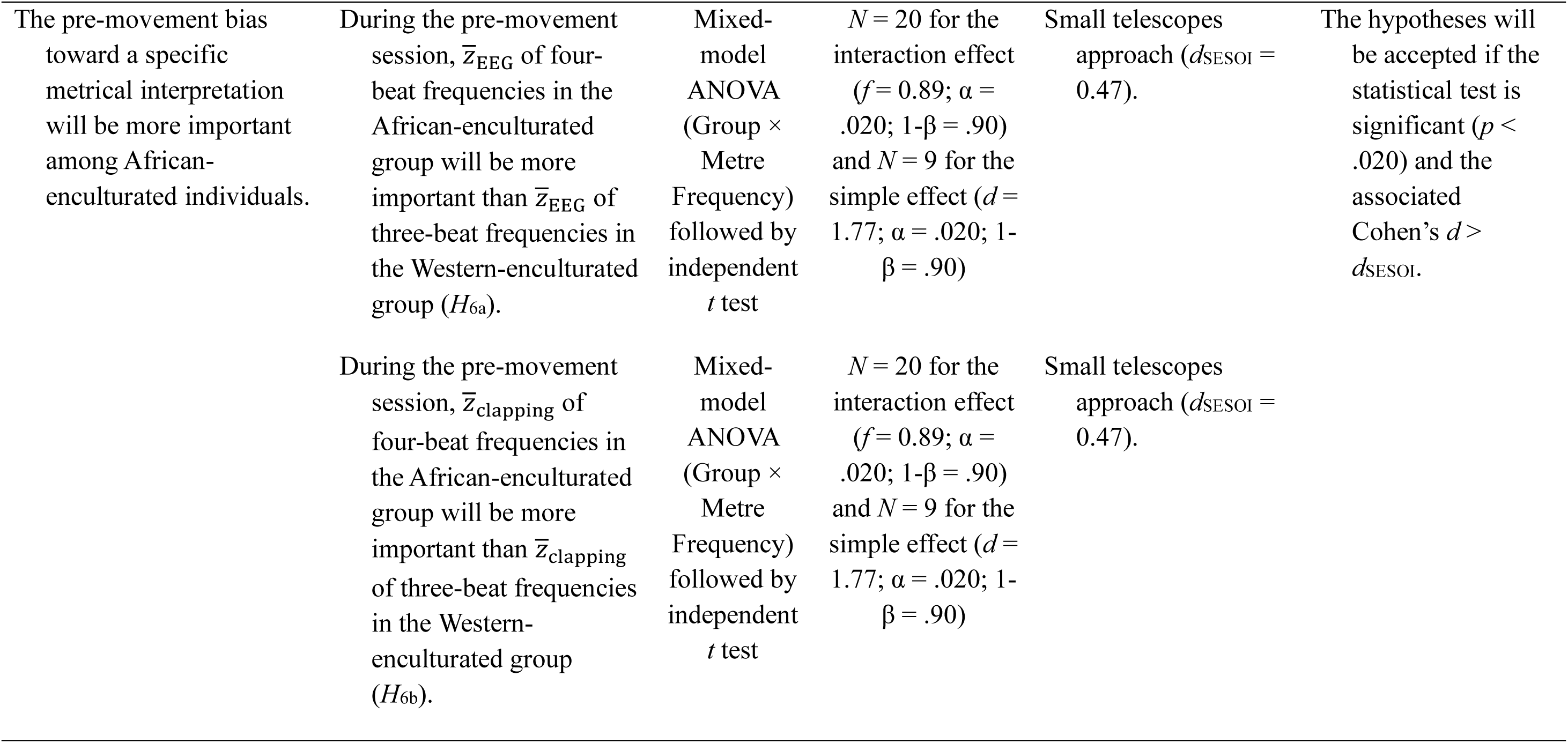
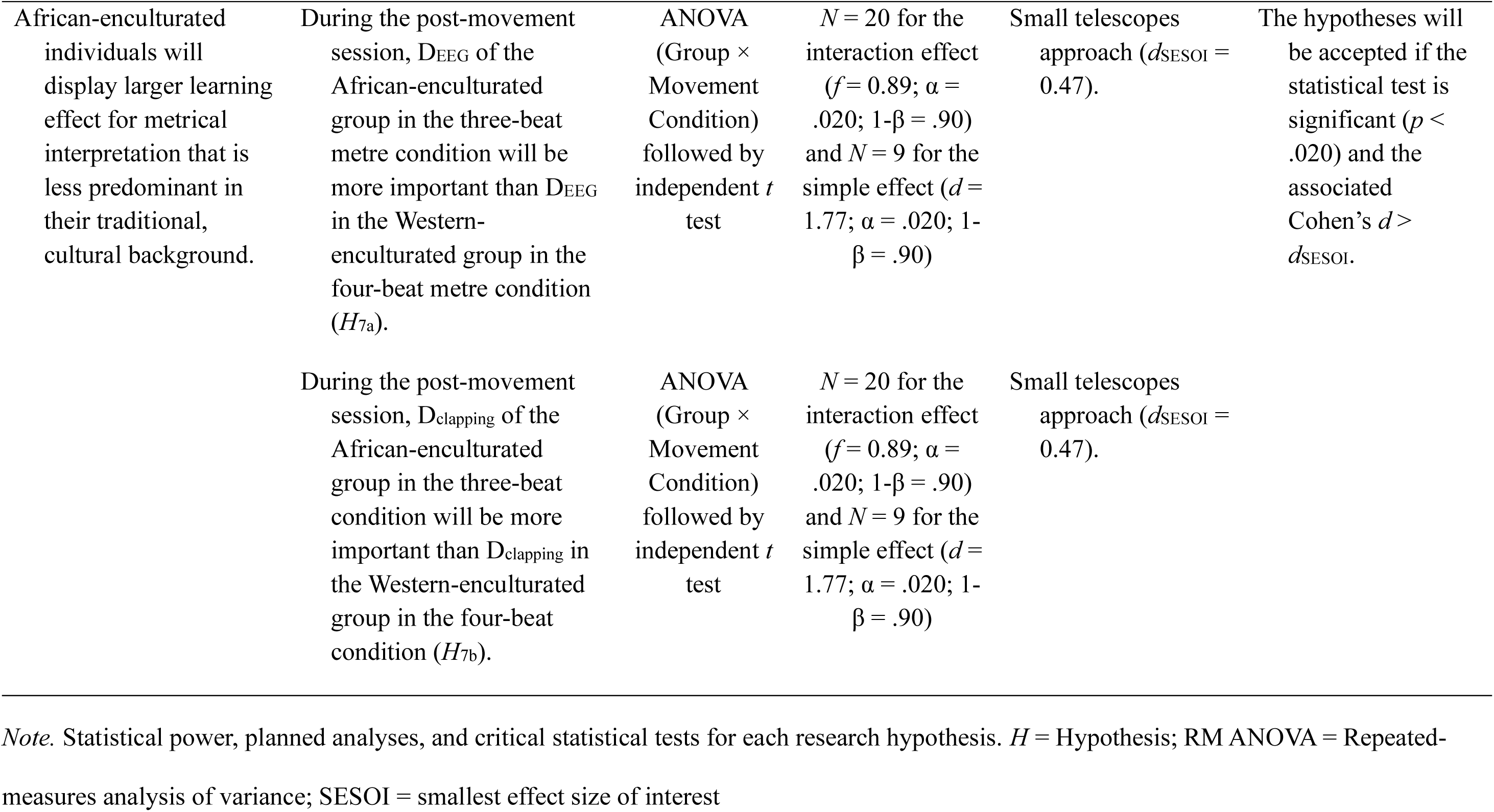
Estimated Required Sample and Effect Sizes.

| **Question** | **Hypothesis** | **Analysis plan** | **Sampling plan** | **Rationale for deciding the sensitivity of the test for confirming or disconfirming the hypothesis** | **Interpretation given to different outcomes** |
|---|---|---|---|---|---|
| **Stage 1 #1 (African-enculturated individuals)** |  |  |  |  |  |
| The amplitude of neural responses at metre frequencies will be enhanced after vs. before the movement session, and this effect will be magnified in the four-beat metre condition. | *z̄*<sub>EEG</sub> will be larger after when compared to before movement (*H*<sub>1a</sub>). | Pairwise *t* test | *N* = 8 (*d* = 1.53; α = .020; 1-β = .90) | Small telescopes approach (*d*<sub>SESOI</sub> = 0.47). | The hypotheses will be accepted if the statistical test is significant (*p* < .020) and the associated Cohen’s *d* > *d*<sub>SESOI</sub>. |
|  | *z̄*<sub>EEG</sub> post movement will be larger for the four-beat metre condition when compared to the three-beat metre condition (*H*<sub>1b</sub>). | Mixed-model ANOVA (Movement Condition × Session) followed by pairwise *t* test | *N* = 20 for the interaction effect (*f* = 0.89; α = .020; 1- β = .90) and *N* = 6 for the simple effect (*d* = 1.77; α = .020; 1-β = .90) | Small telescopes approach (*d*<sub>SESOI</sub> = 0.47). |  |
| Movement will enhance the amplitude of metre frequencies in the clapping signal, and the four-beat metre condition will yield the most powerful effect. | *z̄*<sub>clapping</sub> will be larger after when compared to before movement (*H*<sub>2a</sub>). | Pairwise *t* test | *N* = 6 (*d* = 1.77; α = .020; 1-β = .90) | Small telescopes approach (*d*<sub>SESOI</sub> = 0.47). | The hypotheses will be accepted if the statistical test is significant (*p* < .020) and the associated Cohen’s *d* > *d*<sub>SESOI</sub>. |
|  | *z̄*<sub>clapping</sub> post movement will be larger for the four-beat metre condition when compared to the three-beat metre condition (*H*<sub>2b</sub>). | Mixed-model ANOVA (Movement Condition × Session) followed by pairwise *t* test | *N* = 20 for the interaction effect (*f* = 0.89; α = .020; 1-β = .90) and *N* = 6 for the simple effect (*d* = 1.77; α = .020; 1-β = .90) | Small telescopes approach (*d*<sub>SESOI</sub> = 0.47). |  |
| **Stage 1 #2 (Western-enculturated individuals and cross-cultural comparisons)** |  |  |  |  |  |
| The amplitude of neural responses at metre frequencies will be enhanced after vs. before the movement session, and this effect will be magnified in the three-beat metre condition. | *z̄*<sub>EEG</sub> will be larger after when compared to before movement (*H*<sub>3a</sub>). | Pairwise *t* test | *N* = 8 (*d* = 1.53; α = .020; 1-β = .90) | Small telescopes approach (*d*<sub>SESOI</sub> = 0.47). | The hypotheses will be accepted if the statistical test is significant (*p* < .020) and the associated Cohen’s *d* > *d*<sub>SESOI</sub>. |
|  | *z̄*<sub>EEG</sub> post-movement will be larger for the three-beat metre condition when compared to the four-beat metre condition (*H*<sub>3b</sub>). | Mixed-model ANOVA (Movement Condition × Session) followed by pairwise *t* test | *N* = 20 for the interaction effect (*f* = 0.89; α = .020; 1- β = .90) and *N* = 6 for the simple effect (*d* = 1.77; α = .020; 1-β = .90) | Small telescopes approach (*d*<sub>SESOI</sub> = 0.47). |  |
| Movement will enhance the amplitude of metre-related frequencies in the clapping signal, and the three-beat metre condition will yield the most powerful effect. | *z̄*<sub>clapping</sub> will be larger after when compared to before movement (*H*<sub>4a</sub>). | Pairwise *t* test | *N* = 6 (*d* = 1.77; α = .020; 1-β = .90) | Small telescopes approach (*d*<sub>SESOI</sub> = 0.47). | The hypotheses will be accepted if the statistical test is significant (*p* < .020) and the associated Cohen’s *d* > *d*<sub>SESOI</sub>. |
|  | *z̄*<sub>clapping</sub> post-movement will be larger for the three-beat metre condition when compared to the four-beat metre condition (*H*<sub>4b</sub>). | Mixed-model ANOVA (Movement Condition × Session) followed by pairwise *t* test | *N* = 20 for the interaction effect (*f* = 0.89; α = .020; 1-β = .90) and *N* = 6 for the simple effect (*d* = 1.77; α = .020; 1-β = .90) | Small telescopes approach (*d*<sub>SESOI</sub> = 0.47). |  |
| The behavioural and neural representation of metre in the pre-movement session will be distinct in the African- vs. Western-enculturated participants. | During the pre-movement session, *z̄*<sub>EEG</sub> of four-beat frequencies will be more important than *z̄*<sub>EEG</sub> of three-beat frequencies in the African-enculturated group, and vice-versa in the Western-enculturated group (*H*<sub>5a</sub>). | Mixed-model ANOVA (Group × Metre Frequency) followed by pairwise *t* test | *N* = 20 for the interaction effect (*f* = 0.89; α = .020; 1-β = .90) and *N* = 6 for the simple effect (*d* = 1.77; α = .020; 1-β = .90) | Small telescopes approach (*d*<sub>SESOI</sub> = 0.47). | The hypotheses will be accepted if the statistical test is significant (*p* < .020) and the associated Cohen’s *d* > *d*<sub>SESOI</sub>. |
|  | During the pre-movement session, *z̄*<sub>clapping</sub> of four-beat frequencies will be more important than *z̄*<sub>clapping</sub> of three-beat frequencies in the African-enculturated group, and vice-versa in the Western-enculturated group (*H*<sub>5b</sub>). | Mixed-model ANOVA (Group × Metre Frequency) followed by pairwise *t* test | *N* = 20 for the interaction effect (*f* = 0.89; α = .020; 1-β = .90) and *N* = 6 for the simple effect (*d* = 1.77; α = .020; 1-β = .90) | Small telescopes approach (*d*<sub>SESOI</sub> = 0.47). |  |
| The pre-movement bias toward a specific metrical interpretation will be more important among African-enculturated individuals. | During the pre-movement session, *z̄*<sub>EEG</sub> of four-beat frequencies in the African-enculturated group will be more important than *z̄*<sub>EEG</sub> of three-beat frequencies in the Western-enculturated group (*H*<sub>6a</sub>). | Mixed-model ANOVA (Group × Metre Frequency) followed by independent *t* test | *N* = 20 for the interaction effect (*f* = 0.89; α = .020; 1-β = .90) and *N* = 9 for the simple effect (*d* = 1.77; α = .020; 1-β = .90) | Small telescopes approach (*d*<sub>SESOI</sub> = 0.47). | The hypotheses will be accepted if the statistical test is significant (*p* < .020) and the associated Cohen’s *d* > *d*<sub>SESOI</sub>. |
|  | During the pre-movement session, *z̄*<sub>clapping</sub> of four-beat frequencies in the African-enculturated group will be more important than *z̄*<sub>clapping</sub> of three-beat frequencies in the Western-enculturated group (*H*<sub>6b</sub>). | Mixed-model ANOVA (Group × Metre Frequency) followed by independent *t* test | *N* = 20 for the interaction effect (*f* = 0.89; α = .020; 1-β = .90) and *N* = 9 for the simple effect (*d* = 1.77; α = .020; 1-β = .90) | Small telescopes approach (*d*<sub>SESOI</sub> = 0.47). |  |
| African-enculturated individuals will display larger learning effect for metrical interpretation that is less predominant in their traditional, cultural background. | During the post-movement session, D<sub>EEG</sub> of the African-enculturated group in the three-beat metre condition will be more important than D<sub>EEG</sub> in the Western-enculturated group in the four-beat metre condition (*H*<sub>7a</sub>). | ANOVA (Group × Movement Condition) followed by independent *t* test | *N* = 20 for the interaction effect (*f* = 0.89; α = .020; 1-β = .90) and *N* = 9 for the simple effect (*d* = 1.77; α = .020; 1-β = .90) | Small telescopes approach (*d*<sub>SESOI</sub> = 0.47). | The hypotheses will be accepted if the statistical test is significant (*p* < .020) and the associated Cohen’s *d* > *d*<sub>SESOI</sub>. |
|  | During the post-movement session, D<sub>clapping</sub> of the African-enculturated group in the three-beat condition will be more important than D<sub>clapping</sub> in the Western-enculturated group in the four-beat condition (*H*<sub>7b</sub>). | ANOVA (Group × Movement Condition) followed by independent *t* test | *N* = 20 for the interaction effect (*f* = 0.89; α = .020; 1-β = .90) and *N* = 9 for the simple effect (*d* = 1.77; α = .020; 1-β = .90) | Small telescopes approach (*d*<sub>SESOI</sub> = 0.47). |  |

*Note.* Statistical power, planned analyses, and critical statistical tests for each research hypothesis. *H* = Hypothesis; RM ANOVA = Repeated-measures analysis of variance; SESOI = smallest effect size of interest

Regarding the cross-cultural comparisons, we first hypothesised that a within-group comparison in the pre-movement session would result in higher amplitudes of neural (*H*_5a_) and behavioural (*H*_5b_) responses at metre frequencies in the four-beat metrical interpretation for African-enculturated individuals (data collected in the first Stage 2; Guérin et al., 2026), while European-enculturated individuals (data collected in the second Stage 2, i.e., the present study) would display higher amplitudes in the three-beat metrical interpretation. This pattern of results would indicate enculturated disposition or bias for a certain metric mapping due to long-term musical experience (Benadon, 2020; Blacking, 1967; Locke, 1982). On the other hand, a lack of significant effect would suggest that the context-free rhythm used in the proposed study does not elicit a culturally biased metric mapping. In addition, we hypothesised that African-enculturated individuals would display a stronger pre-movement bias towards the culturally relevant metrical interpretation (i.e., four-beat metre) when compared to European-enculturated individuals (whose music repertoire does not contain this rhythm), both at the brain (*H*_6a_) and behavioural level (*H*_6b_). This interaction effect would confirm that long-term musical experience significantly shapes rhythm processing. Alternatively, an absence of effect would indicate that a richer combination of acoustic cues (e.g., timbre), musical context (e.g., instrumentation richness), and/or listening environment (e.g., traditional ceremony) may be critical to activate culture-specific metre representations.

Finally, we tested whether African-enculturated individuals would show generally greater flexibility in their metrical interpretations. Body movement was found to affect subsequent internal representation of rhythm in European-enculturated individuals when performed following a three-beat metrical interpretation, but not when performed following a four-beat metrical interpretation (Chemin et al., 2014). However, based on the higher prevalence of rhythmic patterns that are metrically malleable (i.e., only weakly suggestive of one specific metric mapping to be preferred over musically-plausible alternatives) in African musical traditions, individuals familiar with these musical repertoires should be prone to perceive them according to different metrical interpretations depending on contextual cues (Cameron et al., 2015; Locke, 2011; Temperley, 2000). Therefore, we expected to find that prior movement executed along the metre less predominant in individual’s cultural background would have larger effect in the case of African-enculturated individuals compared to European-enculturated individuals (*H*_7_). Conversely, an absence of significant effect would denote that (a) the learned association of malleable rhythms with a specific metre (i.e., four beat) in African-enculturated participants is stable (Agawu, 2006; London et al., 2017; Polak, 2010) and flexibility to override it is not part of the perceptual learning processes; or (b) high musical expertise in African-derived music genres is key to switch from one metric interpretation to another (Benadon, 2020; Locke, 1982).

## Methods

### Ethical Clearance

The ethics committee of the Université Catholique de Louvain, Belgium, approved the present study (ref. 2018-353). Informed consent was obtained from all the participants prior to inclusion in the present study. Participants received a financial compensation for their time.

### Participants

Adult volunteers considered eligible to participate in the study were aged between 18 and 45 years, non-musicians and non-dancers, and free of sensory (i.e., no auditory impairment or uncorrected visual impairment) and motor dysfunctions (i.e., no upper- and/or lower-limb disorders), and not self-identify as having psychiatric or neurological disorders. In the present study, non-musicians or non-dancers were defined as those meeting at least two out of the three following criteria: (a) not considering themselves as such, (b) not having more than four years of practice, and (c) not having played an instrument/danced in a concert or performance on stage in front of an audience.

Participants were included in the European-enculturated group if they self-reported that (a) themselves or both their parents have lived, at least for the first 15 years of their lives, in one of the following countries: Belgium, France, United Kingdom, Netherlands, Luxembourg, Germany, Spain, Portugal, Italy, Switzerland; and (b) that they do not simultaneously meet the criteria described for the African-enculturated group (i.e., themselves or both their parents having lived, at least for the first 15 years of their lives, in one of the following countries – Mali, Ivory Coast, Togo, Benin, Cameroon, Gabon, Republic of Congo, or Democratic Republic of Congo). The screening questionnaire is available for consultation in Supplementary File 1.

The sample size for the critical statistical test of each research hypothesis was calculated using R with the ‘pwr’ and ‘WebPower’ packages (code is available here: https://zenodo.org/doi/10.5281/zenodo.10221480). The EEG and behavioural results of Chemin et al. (2014) were used as a parameter for *H*_3_–*H*_7_, with one-tailed tests. For *H*_3_, the power analysis indicated that eight participants would be required for the session effect (*d* = 1.53; α = .02; 1-β = .90) and 20 participants per movement condition would be necessary for the interaction effect between movement condition and session (*f* = 0.89; α = .02; 1-β = .90). For *H*_4_, six participants would be required for the session effect (*d* = 1.77; α = .02; 1-β = .90) and 20 participants per movement condition would be necessary for the interaction effect between movement condition and session (*f* = 0.89; α = .02; 1-β = .90). Therefore, a total sample of 40 participants (i.e., 20 per movement condition) was recruited for the present study.

The small telescopes approach was used to determine the smallest effect size of interest (SESOI; i.e., the difference that is considered large enough to be meaningful; Simonsohn, 2015). Accordingly, the SESOI was set to the effect size that an earlier study would have had 33% power to detect (Lakens et al., 2018). Here again, the behavioural and EEG results of Chemin et al. (2014) were used as parameters for *H*_3_–*H*_7_, with one-tailed tests. The SESOI computations were performed using R (code is available as supplementary material here: https://zenodo.org/doi/10.5281/zenodo.10221480) and the outputs are displayed in Table 1.

### Experimental Procedure and Tasks

#### Experimental Procedure

Each participant was administered three experimental sessions (∼20 min each) on the same day. In the pre- and post-movement sessions, the participant was asked to perform a separate listening and hand-clapping task in a fixed order (see Figure 1). Brain activity of the participant was recorded with EEG during the listening task and behavioural data were collected during the hand-clapping task. In the movement session, half of the participants engaged in the three-beat movement condition while the other half participated in the four-beat movement condition (i.e., between-subjects study design with repeated measures). EEG data was not collected during the movement session. To verify effective behavioural synchronisation in the movement session, an accelerometer was attached to the right foot of the participant and hand-clapping sounds were collected through a microphone. To control for the absence of body movement during the pre- and post-movement sessions, the accelerometer was placed on the participant’s head. More specifically, the objective was to ensure that any enhancement of EEG responses at metre-related frequencies could not be attributed to unintentional rhythmic head movements during the EEG recording.

In the pre- and post-movement sessions, the participant was seated in a comfortable chair, with their head resting against the back of the chair. In these sessions, the participant was instructed to relax, avoid any unnecessary movement, and keep their eyes fixated on a marker displayed on the wall ∼1 m in front of them (to minimise large eye movements). During the movement session, the EEG electrode cables were unplugged from the amplifier and attached on the participant’s shoulders to free their movements.

#### Auditory Stimulus

##### Description

The rhythmic pattern used throughout the experiment originates from West and Central Africa, where it often functions as a timeline pattern. It is variously addressed as Bembé or standard bell (Locke, 1982; Toussaint, 2003), among other denominations. In this experiment, this pattern had a duration of 2.4 s and was seamlessly repeated 17 times to form a long sequence, with a total duration of 40.8 s (see Figure 1, Panel A). Its ‘x.x.xx.x.x.x’ structure is based on a 12-intervals grid (200 ms × 12 = 2.4 s). The specific arrangement of seven 200-ms sound events (depicted by the ‘x’, and made of a 200-Hz pure tones with 10-ms rise and 50-ms fall linear ramps) and five 200-ms silent intervals (depicted by the ‘.’) results in a sequence of intervals whose proportions relate by 2:2:1:2:2:2:1.

**Figure 1.**
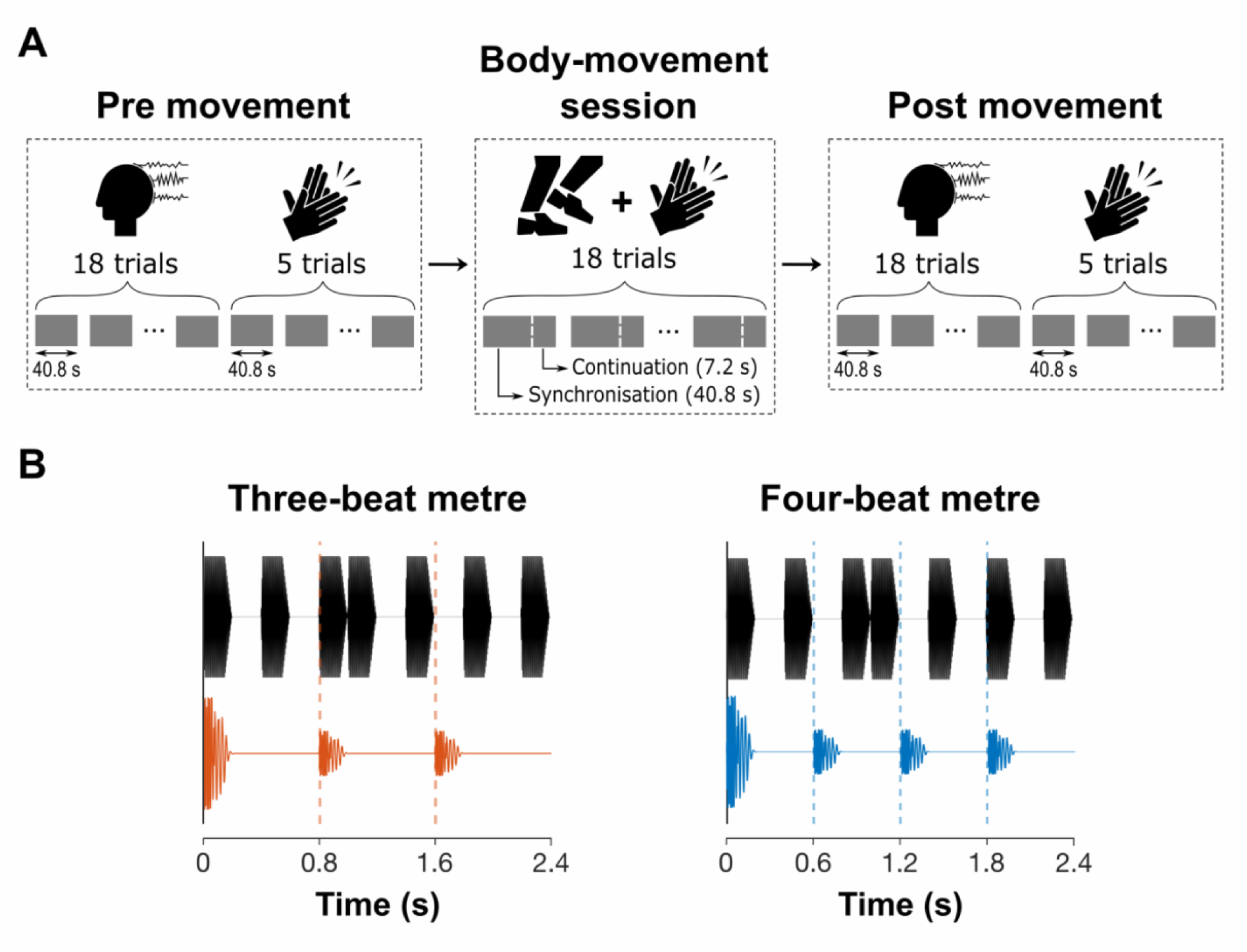
Experimental Design and Material. *Note.* Panel A: Diagrammatic representation of the experimental design. Panel B: Rhythmic pattern with the overlaid drum sound that was used during the body-movement session in the three-beat (left; corresponding to binary grouping of the grid intervals) and four-beat (right; ternary grouping of the grid intervals) metre condition. Icon sources: ‘EEG’ by Aenne Brielmann, ‘Clap hand’ by Ainul Muttaqin, and ‘Dancing’ by Jack (modified) from the Noun Project under CC BY 3.0 license.

This rhythmic stimulus is particularly relevant to the present study for several reasons. Firstly, the rhythmic pattern is culturally valid due to its wide use across musical traditions in Central and West Africa (Locke, 1982; Temperley, 2000). Yet, the pattern can be presented in a decontextualized fashion for the purposes of the current study (e.g., by using pure tones instead of a clave sound that typically delivers the pattern in stylistically valid contexts), thus minimising the interference caused by non-rhythmic contextual cues in participants familiar with musical repertoires containing this pattern. Unlike stimuli used in the majority of prior studies (e.g., Chemin et al., 2014; Phillips-Silver & Trainor, 2005, 2007), the groups of tones making up the pattern are arranged in a way that a tone does not systematically coincide with each beat, thus reducing the likelihood of acoustic or low-level sensory confounds (see Lenc et al., 2021; Nozaradan et al., 2016). This holds for beat pulses that are used in both the three- or four-beat metre condition. Moreover, an overlap between the internal beat and the arrangement of tones in the rhythm cannot be achieved by simply shifting the phase (or alignment) of the beat with respect to the stimulus.

In the movement session, a metronome-like acoustic pulse was added to the auditory stimulus and served as a cue to the beat from the targeted metre. This pulse consisted of a low-pitched drum sound presented isochronously with an inter-onset interval of 800 ms in the three-beat metre condition and 600 ms in the four-beat metre condition, thus yielding three or four drum cues per repetition of the 2.4-s rhythmic pattern, respectively. In the three-beat metre condition, the pulses were aligned with the first, fifth, and ninth time point on the grid used to generate the rhythmic pattern. In the four-beat metre condition, the pulses occurred at the first, fourth, seventh, and tenth grid point (see Figure 1, Panel B). The drum sound coinciding with the first grid point was accented (sound intensity increased by 2.5 dB) to emphasise the onset of each repetition of the pattern. Three additional repetitions of the rhythmic pattern without the overlaid pulse were appended at the end of the auditory stimulus (40.8 s of auditory stimulation with the overlaid pulse and 7.2 without, for a total trial duration of 48 s; see Figure 2, Panel C). The three auditory stimuli were generated using MATLAB (version R2022a; MathWorks, Portola Valley, CA).

##### Sound Analysis

To control for acoustic or low-level sensory confounds that may bias the results, it is critical to first measure how prominent the periodicities corresponding to the three- and four-beat metrical interpretations are in the rhythmic stimulus (Lenc et al., 2021). To measure this, the amplitude envelope of the 40.8-s auditory sequence was extracted using a Hilbert transform and converted into the frequency domain using a fast Fourier transform (Lenc et al., 2021; Nozaradan et al., 2017), allowing to estimate the prominence of periodicities in the continuous modulation of the stimulus acoustic features. The obtained envelope spectrum contains 12 distinct amplitude peaks (see Figure 2, Panel A), corresponding to the repetition frequency of the whole rhythmic pattern (i.e., 1/2.4 s = 0.42 Hz) and its harmonics up to the shortest intervals between single events (i.e., 1/0.2 s = 5 Hz; Lenc et al., 2021). To match analysis of the EEG signals (see below “EEG Data” subsection), the first and last frequency (i.e., 0.42 and 5 Hz, respectively) of the spectrum were discarded from further computation.

To assess the relative prominence of frequencies considered as related to the metre vs. the other, metre-unrelated frequencies, the magnitudes of responses at the 10 frequencies of interest were then converted into *z* scores following Equation 1 (see Figure 2, Panel B; Lenc et al., 2018):

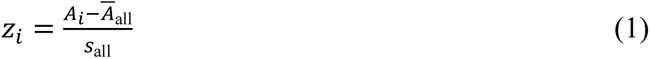

where *i* is a given frequency of interest, *A* is the amplitude, and *s* is the standard deviation. Finally, the obtained *z* scores were averaged across metre frequencies (i.e., the frequency corresponding to the metre periodicity and harmonics: 1.25 and 3.75 Hz in the three-beat condition, and 0.83, 1.67, 3.33 and 4.17 Hz in the four-beat condition). Note that the sixth frequency (i.e., 2.5 Hz) was dismissed as it is found in both metrical interpretations. As displayed in Figure 2 (Panel C), the stimulus contains a virtually equivalent low acoustic energy (*z* scores < 0) at either of the two metre periodicities considered here, when compared to the remaining frequencies constituting the envelope spectrum of the rhythm.

**Figure 2.**
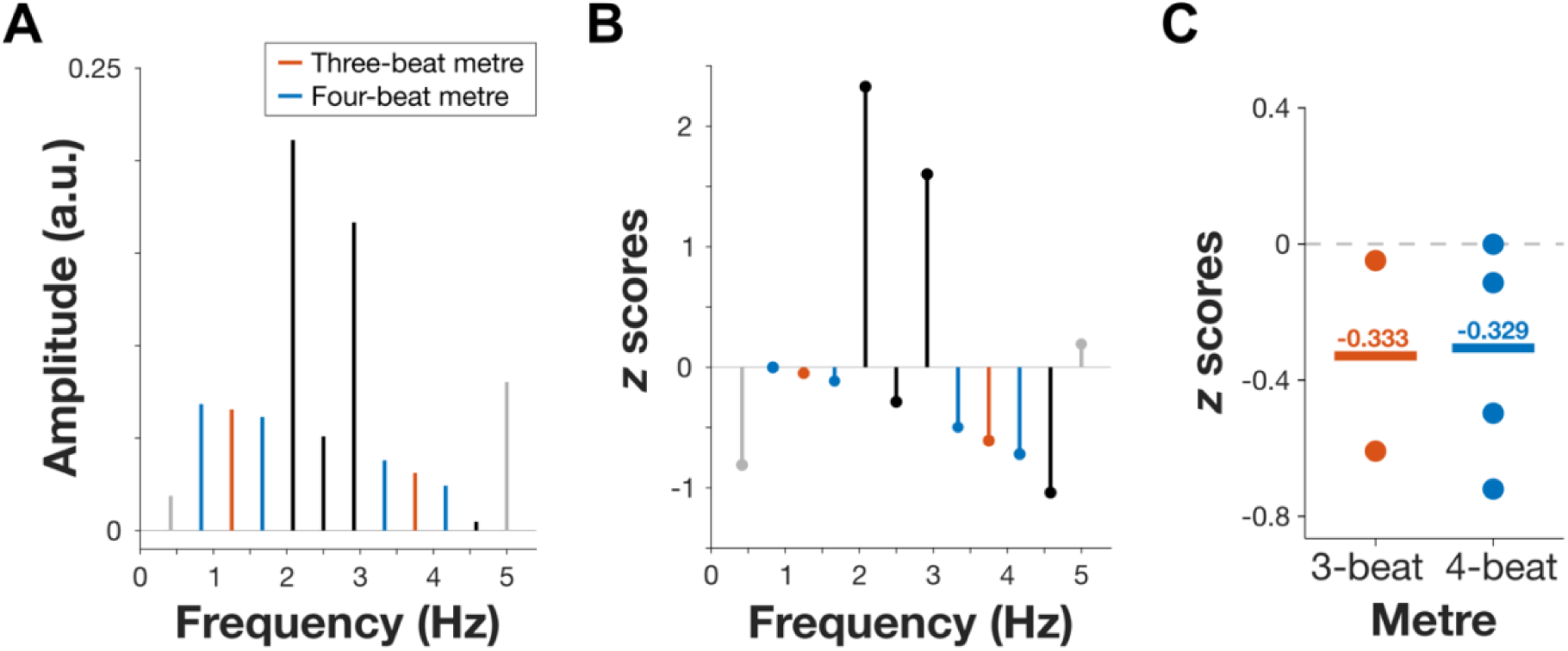
Auditory Stimuli Analyses. *Note.* Panel A: Spectrum of the acoustic stimuli. The grey bars represent the first and last frequency of the spectrum that were discarded (see “Sound Analysis” subsection). Panel B: Normalised spectrum amplitudes. Panel C: Averaged *z* scores. Each dot represents an individual frequency, and the horizontal line represents the mean value. Three-beat metre related frequencies (i.e., 1.25 and 3.75 Hz) are highlighted in orange, four-beat metre related frequencies (i.e., and 0.83, 1.67, 3.33, and 4.17 Hz) in blue, and meter unrelated frequencies in black. a.u. = arbitrary unit.

#### Tasks Description

The auditory stimuli were presented binaurally via insert earphones (ER-2, Etymotic Research; air-conducted sound from the level of the participant’s clavicle to decrease magnetic interferences), connected to a Fireface UC audio interface (RME Audio, Haimhausen, Germany; sampling frequency = 44100 Hz; sound volume = 73 dB sound pressure level [SPL]). In the listening task (i.e., during which EEG signals were collected), the auditory stimulus was played to the participant while they were required to perform an orthogonal task to encourage attentive listening. More precisely, the participant was instructed to detect speed reduction in the temporal structure of the auditory stimulus and report their response at the end of each trial (i.e., to avoid speech-related artifacts during the EEG recording). This tempo change was applied to the tenth repetition of the rhythmic pattern within the trial by increasing the spacing of the underlying time grid by 7.5%, lengthening the duration of that repetition from 2.4 s to 2.58. There was a total of two trials per session containing this deviant period (with those trials being randomly positioned across participants), and these trials were discarded from further analyses. In the hand-clapping task (i.e., which directly followed the listening task in both the pre- and post-movement sessions; see Figure 1), the participant was instructed to clap along with the beat they perceived in the auditory stimulus (‘Clap your hands as you would clap in sync with the music at a concert’).

During the movement session (i.e., without EEG recordings), the participant was asked to step on-the-spot and clap with their hands (i.e., whole-body movements) in synchrony with the beat according to a specific metrical interpretation of the rhythmic pattern, as indicated with the drum cue. In the last three repetitions of the rhythmic pattern, the pulse prompter stopped, and the participant thus needed to continue synchronising to the same metrical interpretation without the pulse prompter (i.e., synchronisation-continuation task; see e.g., Repp, 2001; Rose et al., 2021). Detailed task instructions can be found in Supplementary File 1.

#### Experimental Design

The experiment used a fixed block-design procedure (see Figure 1), with each trial lasting 40.8 s in the pre- and post-movement sessions and 48 s in the movement session. The pre- and post-movement sessions were composed of 18 trials for the listening task (including two randomly placed trials containing the deviant period to be detected for the orthogonal task), followed by five trials for the hand-clapping task. The movement session consisted of 18 trials. To assess the participant’s familiarity with the stimulus, they were asked during a debriefing session at the end of the experiment whether they recognised the rhythmic pattern. The total duration of the experimental procedure was ∼1 hr.

### Data Acquisition and Pre-processing Analyses

Data acquisition was performed using an ActiveTwo system (BioSemi, Amsterdam, Netherlands) and facilitated by the ActiView software (version 8.13). All the pre-processing analyses were performed using MATLAB (version R2022a). Data collection and analysis were not performed blind to the conditions of the study. To avoid a confounding effect of the experimenter, the first and second authors of this article (who each led one of the two Stage 2 articles) each collected data from half of the two groups. Pilot tests were run (*n* = 1 in the three- and four-beat movement condition) to confirm that the proposed experimental protocol and data collection are logistically feasible and that planned analyses allowed us to test the research hypotheses (see Supplementary File 2).

#### EEG Data

The EEG data were recorded with 64 Ag/AgCl pin-type active electrodes placed on the participant’s scalp according to the International 10–20 system guidelines for standard electrode placement (Jasper, 1958). In addition, two flat-type active electrodes were located over the left and right mastoids. Signals were referenced to the common-mode sense electrode and digitised at a 1024-Hz sampling rate. Electrodes offset relative to the common mode sense (CMS) and driven leg (DRL) electrode loop was kept below ± 50 mV.

**Figure 3.**
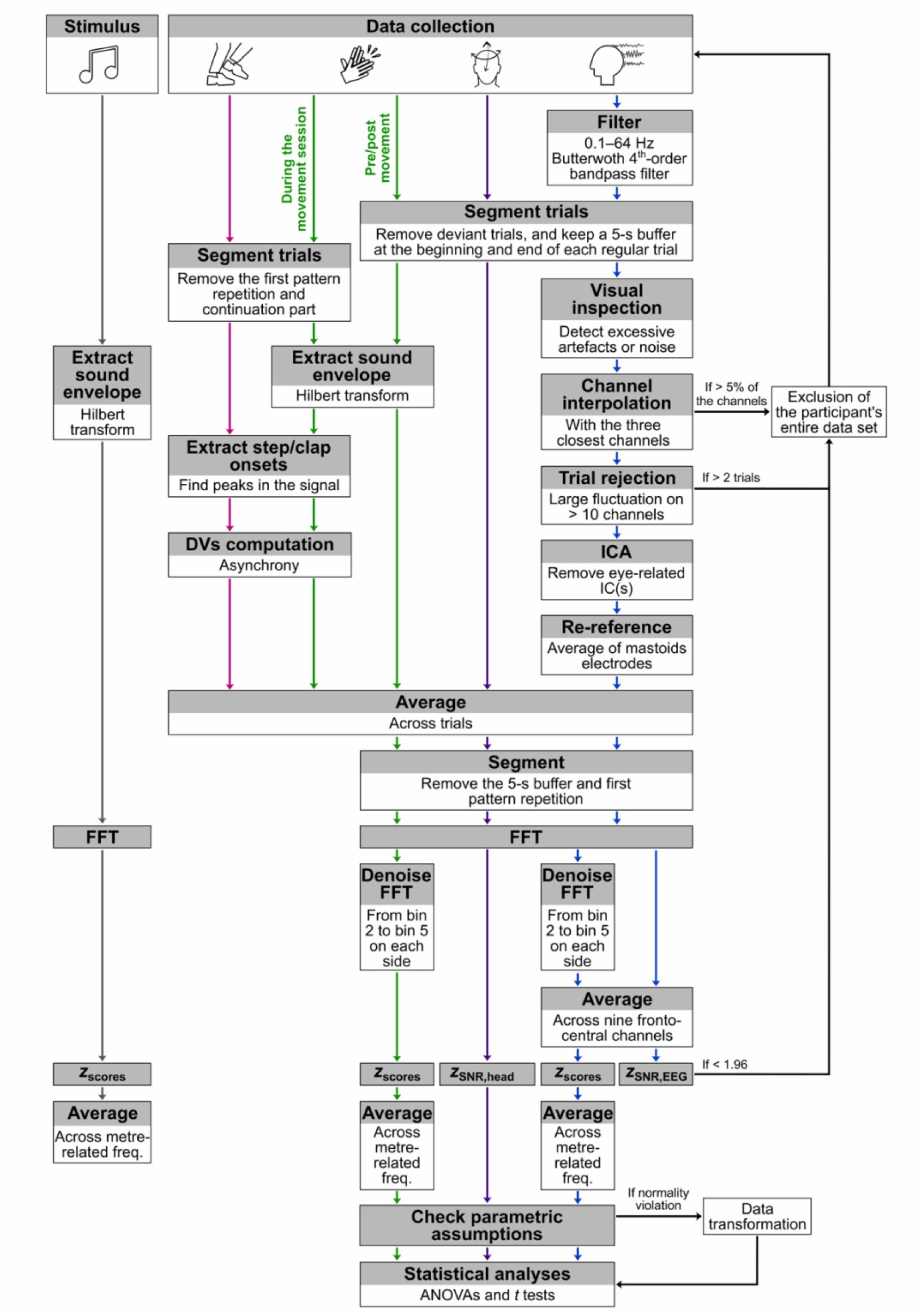
Data-Processing Pipeline. *Note.* ICA = independent component analysis; FFT = fast-Fourier transform; freq. = frequency; ANOVA = analysis of variance. Icon sources: ‘Music and multimedia’ by Colourcreatype (modified), ‘Dancing’ by Jack (modified), ‘Clap hand’ by Ainul Muttaqin, ‘Head’ by Hunotika (modified), and ‘EEG’ by Aenne Brielmann (modified) from the Noun Project under CC BY 3.0 license.

The EEG data were pre-processed using Letswave6 built-in functions (https://github.com/NOCIONS/letswave6) and custom MATLAB scripts. The raw data was band-pass filtered using a 0.1–64 Hz Butterworth filter (4th order) in order to eliminate very slow drifts and high frequencies irrelevant to the present study (while also allowing further down sampling of the data if necessary). The filtered signals were segmented from -5 s to +45.8 s (i.e., 5-s buffer at the beginning and end) with respect to the onset to each trial. Based on visual inspection, channels containing excessive artefacts or noise were linearly interpolated using the three closest channels (based on Cartesian coordinates). Note that a channel that was interpolated in one EEG session was also interpolated in the other EEG session of the same participant to prevent confounds. 1.4% of the channels were interpolated on this basis. In addition, trials showing excessive artefacts were rejected. Across all participants, seven trials were rejected on this basis. The full data set of a participant was removed prior to further analyses if > 15% of the channels were interpolated and/or > 3 trials per session were rejected (see Figure 3). Five participants were removed on this basis. All excluded participants were replaced to ensure that *n* = 20 per group.

Independent component analysis was applied to concatenated segments (from 0 to 40.8 s relative to the trial onset) of all trials and sessions, down-sampled to 256 Hz with the purpose of reducing computation time. For each participant, the independent component related to eye blinks was identified through visual inspection of the first 10 independent components’ waveform and topography, and removed from the EEG signals. Data were then re-referenced to the mean of the two mastoids electrodes, averaged across trials, and epoched from 2.4 to 40.8 s with respect to trial onset (i.e., removal of the 5-s buffer and first pattern repetition), resulting in epochs of 38.4 s.

For each electrode, the averaged waveforms were transformed into the frequency domain using fast Fourier transform, yielding a spectrum of signal amplitudes (in μV) ranging from 0 to 512 Hz, with a frequency resolution of 0.026 Hz (i.e., 1/38.4 s). To obtain valid estimates of the EEG responses, the contribution of residual background noise was minimised by subtracting, at each frequency bin, the mean amplitude of the four neighbouring bins (2nd to 5th on both sides; see Bouvet et al., 2020; Lenc et al., 2023). The frequencies were then averaged across a cluster of nine fronto-central electrodes (i.e., F1, Fz, F2, FC1, FCz, FC2, C1, Cz, C2), which have been found to exhibit strong frequency-tagged responses to rhythmic stimuli in previous studies (see Nozaradan et al., 2017; Nozaradan et al., 2012; Nozaradan et al., 2016).

For each participant and session, the amplitude was measured at frequencies of interest that are defined based on the temporal structure of the rhythmic pattern. Specifically, these frequencies of interest corresponded to the pattern repetition rate and harmonics (1/2.4 s = 0.42 Hz), up to the frequency equivalent to the shortest interval between the onset of individual sounds composing the rhythmic pattern (1/0.2 s = 5 Hz). This frequency range of interest was determined based on previous studies (see e.g., Lenc et al., 2023, 2020), showing that surface EEG responses to rhythmic acoustic patterns – similar to the one that was used in the present study – mainly project onto this frequency range. From the resulting set of 12 harmonic frequencies, the first frequency (i.e., 0.42 Hz) was discarded prior to further analyses, because it is located in a frequency range that is typically strongly affected by the characteristic 1/*f* background noise observed in EEG spectra (i.e., prone to unreliable measurement; Cirelli et al., 2016; Lenc et al., 2023). The last harmonic frequency (i.e., 5 Hz) was also dismissed, as its amplitude is likely driven by the shape of the individual 200-ms sounds composing the rhythmic pattern (see Figure 2, Panel A, for depiction of these frequencies as identified in the modulation spectrum of the stimulus).

From this set, the purpose of the study was to assess the relative prominence of frequencies considered as related to the metre periodicity vs. the other, metre-unrelated frequencies (Lenc et al., 2018). To this aim, the amplitude at each of these 10 frequencies of interest were converted into *z* scores (see Equation 1). Finally, the obtained *z* scores were averaged across metre frequencies (i.e., 1.25 and 3.75 Hz in the three-beat condition [i.e., *z̄*_EEG,3−beat_], and 0.83, 1.67, 3.33, and 4.17 Hz in the four-beat condition [i.e., *z̄*_EEG,4−beat_]). Along the lines of the sound analysis, the sixth frequency (i.e., 2.5 Hz) was dismissed as it is found in both metrical interpretations. In each condition, Δ_EEG_ was also computed as the difference between *z*_EEG,3-beat_ and *z*_EEG,4-beat_ in the African-enculturated group (i.e., a positive value indicates more activity at three-beat frequencies when compared to four-beat frequencies) and between *z*_EEG,4-beat_ and *z*_EEG,3-beat_ in the European-enculturated group.

#### Behavioural Data

##### Hand Clapping

Hand clapping was collected using a microphone (ATR20; Audio-Technica, Machida, Japan) and digitised through the Fireface UC audio interface (sampling rate = 44100 Hz).

##### Pre- and Post-Movement Sessions

The continuous sound signal recorded during the pre- and post-movement sessions was segmented into epochs lasting 38.4 s (from 2.4 to 40.8 s with respect to trial onset). Note that the first pattern repetition of each epoch was removed to match epoching of the EEG data. Claps were detected in the sound signal using the ‘findpeaks’ function and IRIs were computed for each trial.

The recorded clapping signal was also analysed in the frequency domain, similarly to the EEG and sound signals. The continuous sound signal was averaged across trials. The amplitude envelope of this mean signal was extracted using a Hilbert transform and transformed in the frequency domain using a fast Fourier transform (frequency resolution = 0.026 Hz; i.e., 1/38.4 s trial duration). To match with the analysis procedure applied on EEG data, noise subtraction was also applied to the obtained spectra. Finally, *z̄_c_*_lapping_ was computed following the same method described for the EEG data (see Equation 1). In each condition, Δ_clapping_ was also computed as the difference between *z*_clapping,3-beat_ and *z*_clapping,4-beat_ in the African-enculturated group (i.e., a positive value indicates more activity at three-beat frequencies when compared to four-beat frequencies) and between *z*_clapping,4-beat_ and *z*_clapping,3-beat_ in the European-enculturated group.

##### Movement Session

The continuous audio signal of clapping obtained from participants instructed to synchronise clapping to the drum cue was segmented into epochs lasting 45.6 s (from 2.4 to 48 s with respect to trial onset). Claps were detected using a find peaks function applied onto the envelope extracted from the recording signals. The signed asynchrony was computed as the difference between each clap and its associated pulse. Signed asynchrony is negative when the clap is preceding the targeted drum cue, and positive when the clap is following the targeted drum cue. Using circular statistics, the vector strength of the asynchronies was then computed as a synchronisation index with the pulse prompter, with values ranging from 0 (i.e., no synchronisation) to 1 (i.e., maximum synchronisation; Fisher, 1995; Large et al., 2015).

##### Stepping

Stepping performed during the movement session was recorded using an accelerometer placed on the participant’s right foot (ADXL335; Adafruit, New York, USA), and digitised through the BioSemi analog input box (sampling rate = 1024 Hz). As for the hand-clapping data, the obtained continuous acceleration signal was segmented into epochs lasting 45.6 s (from 2.4 to 48 s with respect to trial onset), steps were detected using a find peaks function (the detected peaks corresponded to the initial-contact phase; see Buckley et al., 2020; Sant’Anna & Wickström, 2010). The vector strength of the asynchronies was computed following the same method described for the hand-clapping data.

#### Control Measures

##### Effectiveness of Auditory Stimulation

A prerequisite to our hypotheses was the ability to capture the neural responses to an auditory rhythm with EEG. As a control measure for this assumption, the frequencies of interest as determined above (i.e., 0.83, 1.25, 1.67, 2.08, 2.5, 2.92, 3.33, 3.75, and 4.17 Hz) should significantly stand out relatively to background noise in the EEG signal (see Lenc et al., 2018; Nozaradan et al., 2018; Nozaradan, 2014). Thus, as a positive control, an index of standardised signal-to-noise ratio (*z*_SNR,EEG_) of the frequencies of interest was computed from the raw, non-subtracted amplitude spectrum of EEG data averaged across the fronto-central channels (see Figure 3; Bottari et al., 2020; Vettori et al., 2020).

In each participant’s averaged spectrum (without noise subtraction), the amplitude at each frequency of interest along with its 20 neighbouring bins (10 on both sides, representative of local background noise) was selected, thus resulting in 10 segments of 21 values. These segments were then averaged, yielding an averaged segment where the 11th value thus corresponded to the averaged amplitude across the 10 frequencies of interest. This averaged segment was then standardised into a *z* score with Equation 2:

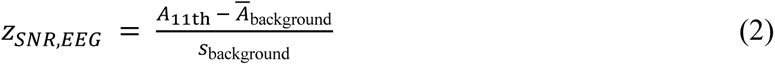

where *A* is the amplitude and *s* is the standard deviation. This index served as a measure of the overall prominence of EEG responses to the auditory stimulus over background noise.

##### Absence of Rhythmic Head Movements During EEG Recordings

A possible confounding factor of the present study was that the selective enhancement of EEG responses at metre frequencies was not due to neural responses per se, but to unintentional rhythmic movements of the participant’s head while they listened to the rhythmic stimulus. To control for this potential artefact, head movements were recorded using an accelerometer during the listening trials of the pre- and post-movement sessions. The *z*_SNR,head_ at metre frequencies was computed following the same method described for the EEG data (see Equation 3), as an index of head movement synchronisation at metre frequencies.

### Statistical Analyses

#### Data Eligible for Analysis

##### Outcome-Neutral Criteria

As described in more details above, only data coming from participants with ≤ 5% of interpolated channels and ≤ 2 rejected trials per session were analysed (see Figure 3).

##### Positive Control

No participant’s data set was excluded from the analyses because *z*_SNR,EEG_ < 1.96 (i.e., α > .020), indicating that neural responses were elicited by the rhythmic stimulus in every participant.

#### Performed Analyses

R was used for the statistical analyses, with alpha set at *p* < .020 (i.e., in accord with the strictest available stipulations from the list of *PCI RR*-friendly journals). For each statistical comparison, the effect sizes (i.e., η^2^_p_, Cohen’s *d,* Wilcoxon effect size *r*) are reported as a quantification of the experimental-effect magnitude and interpreted in accord with Cohen’s (1988) guidelines. For effect sizes that are presented as Cohen’s *d*, *d* < 0.5 is considered as small, *d* ≥ 0.5 as medium, and *d* ≥ 0.8 as large. Where effect sizes are presented as η^2^_p_, η^2^_p_ ≥ .01 is considered as small, η^2^_p_ ≥ .06 as medium, and η^2^_p_ ≥ .14 as large. To test the robustness of our statistical outcomes (for the importance of conducting multiverse analyses, see Wagenmakers et al., 2023), linear mixed models were also used to test each hypothesis (with the ‘lme4’ and ‘emmeans’ packages), and the results are reported in Supplementary File 3.

To examine *H*_4_, two-way mixed-model analysis of variance (ANOVA; Session [pre vs. post movement] × Movement Condition [three- vs. four-beat metre]) was applied on the two dependent variables, *z̄*_EEG_ and *z̄*_clapping_. To demonstrate that periodic head movements did not contribute significantly to the effects found in the EEG (if any), an identical ANOVA model was applied on *z*_SNR,head_.

Normality of residuals was checked using the R ‘performance’ package (Lüdecke et al., 2021); if violated, the data will be normalised using a transformation that will be contingent on data distribution curves (e.g., log10, cube root). Where Mauchly’s tests indicated violations of the sphericity assumption, Greenhouse–Geisser corrections were applied. Independent and pairwise post hoc *t* tests with Bonferroni adjustments for multiple comparisons were used where necessary to identify where differences lie.

## Results

### Level of Bias Control

Level 6. Data collection commenced during the later part of Stage 1 peer review; however, since no changes to the design were made after this point, the risk of bias due to prior data observation remained zero and the manuscript therefore qualified for Level 6.

### Data Screening

In the European-enculturated group of participants, data screening identified one univariate outlier associated with *z̄*_EEG_, as well as with vector strength of the asynchronies for both the clapping and stepping performed during the body-movement session. These outliers were corrected using a winsorization procedure (Sullivan et al., 2021), bringing their values within the range of −3.29 < *z* < +3.29 (Tabachnick & Fidell, 2018). To ensure a normal distribution of residuals, a square-root transformation was applied on *z̄*_clapping_, and a rank-based inverse normal transformation was performed on the vector strength of the clapping and stepping asynchronies. Finally, stepping responses from two participants were excluded because step onsets could not be reliably extracted due to noisy signals. For the cross-cultural comparison, two outliers in pre-movement neural responses were corrected using the same winsorization procedure, and a rank-based inverse normal transformation was also applied to both pre- and post-movement behavioural responses.

Demographic characteristics of both participant groups, together with their ratings of ease, likeability, and familiarity with the rhythmic pattern, are illustrated in Figure 4. Ordinal logistic regressions were conducted on ratings of ease, likeability, and familiarity with the rhythmic pattern to compare the two groups. Ease ratings differed significantly, χ²(1) = 32.00, *p* < .001, with African-enculturated participants finding it easier to perform the clapping task. In contrast, no group difference emerged for likeability, χ²(1) = .001, *p* = .967. Familiarity ratings showed a trend toward lower scores in European-enculturated participants, χ²(1) = 4.81, *p* = .028, which did not reach the significance threshold (α = .020).

**Figure 4.**
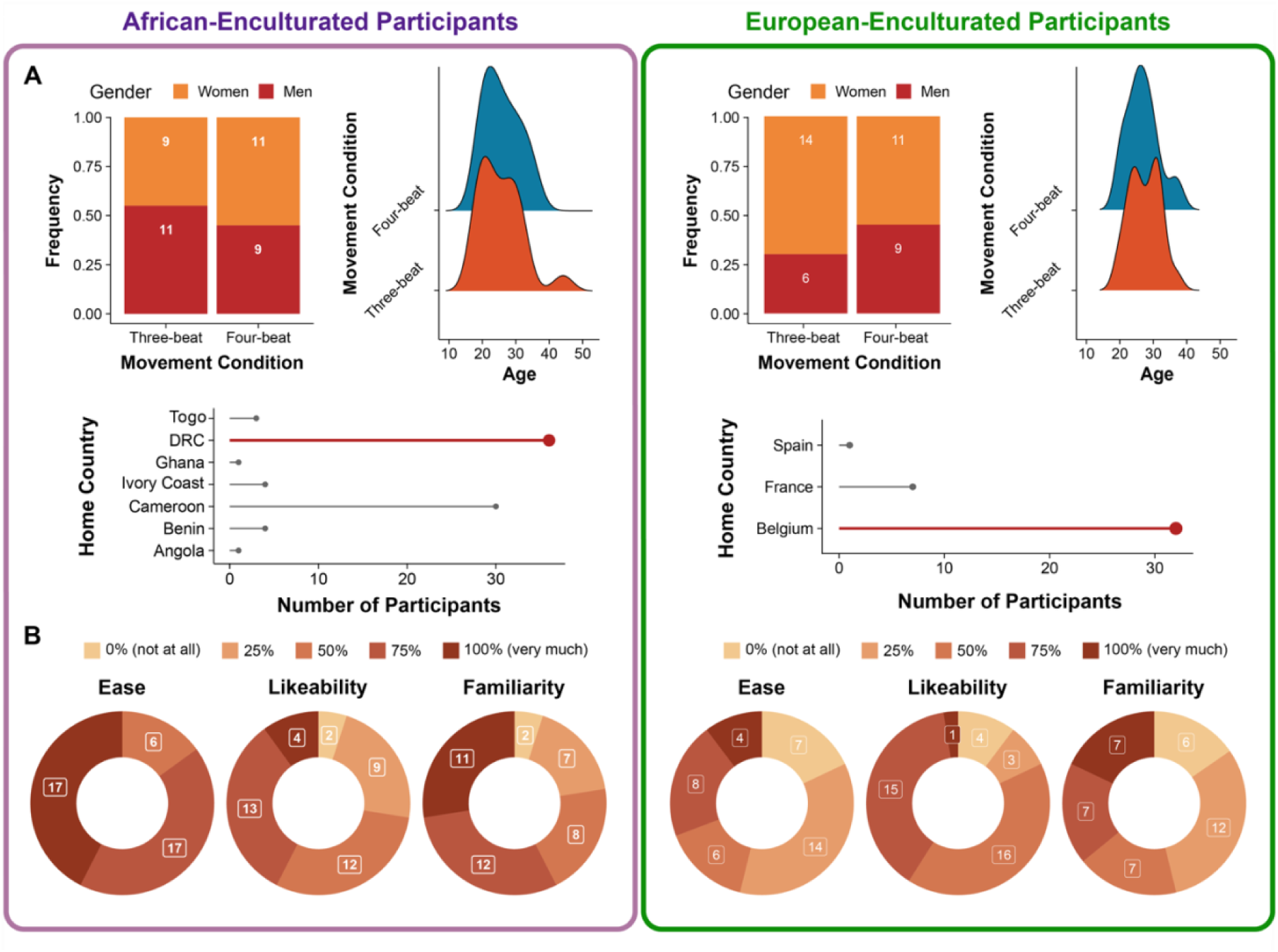
Demographic Data and Familiarity with the Rhythmic Pattern. *Note.* Panel A: For each group, demographic information (gender, age, and country of origin). For the country of origin, the home country of the participant was used only when themselves have lived in this country for the first 15 years of their lives; otherwise, the home country of the participant’s parents was used. DRC = Democratic Republic of Congo. Panel B: Ease, likeability, and familiarity with the rhythmic pattern. Data were collected at the end of the experimental session using a 5-point Likert scale (see Supplementary File 1). Overall, ease ratings were significantly higher in the African-enculturated group, whereas likeability and familiarity did not differ significantly between groups. Data from African-enculturated participants are reproduced with permission from Guérin et al. (2026).

### EEG Responses of African- and European-Enculturated Participants

For European-enculturated participants, the ANOVA showed no significant main effect of session, *F*(1, 38) = .02, *p* = .877, η^2^_p_ < .01, or movement condition, *F*(1, 38) = 3.47, *p* = .070, η^2^_p_ = .08 (see Figure 5). The Session × Movement Condition interaction was also non-significant, *F*(1, 38) = 0.13, *p* = .716, η^2^_p_ < .01. Overall, the results indicated that the amplitude of neural responses at metre frequencies were not enhanced after vs. before the movement session in the European group.

**Figure 5.**
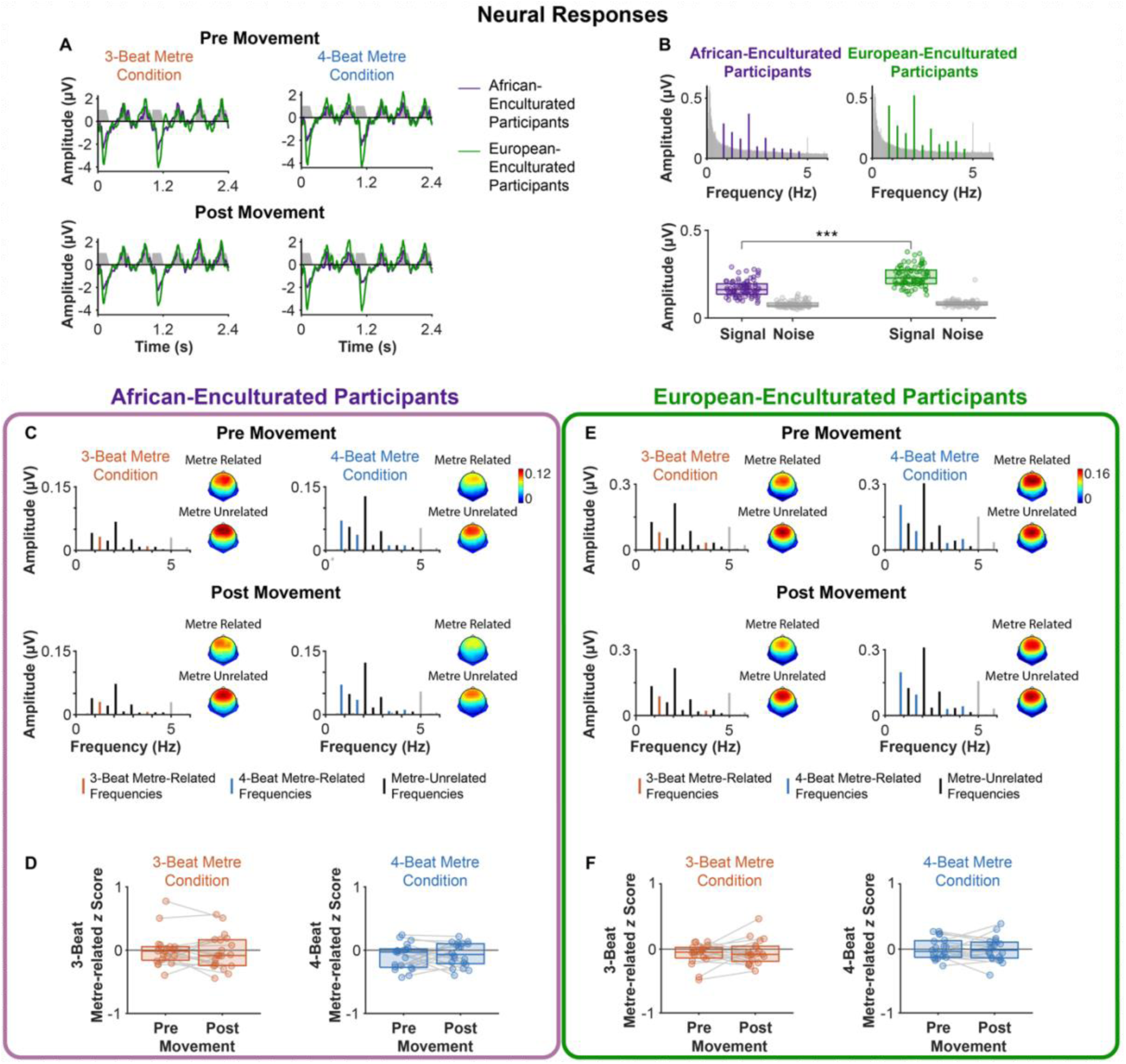
Neural Responses during the Pre- and Post-Movement Session. *Note*. Panel A: Time domain EEG signals averaged across participants for each group, and across pattern repetition chunks, shown for both sessions and conditions. EEG signals are overlaid with the stimulus envelope (in grey). Panel B: For each group, amplitude spectra of neural responses averaged across participants, sessions, and conditions. All frequencies of interest, irrespective of whether they are metre-related or metre-unrelated, are highlighted in green and purple for African- and European-enculturated participants, respectively. Below is the amplitude of the signal averaged across all frequencies of interest, together with the noise amplitude averaged across the 10 frequency bins adjacent to each frequency of interest. Each circle represents one participant in each session and condition. Panel C and E: For each group, amplitude spectra of neural responses averaged across participants, separately for each session and condition. Three-beat and four-beat related frequencies are highlighted in red and blue, respectively, and metre-unrelated frequencies are shown in black. Panel D and F: For each group, *z* scores (scaled between -1 to 1 for visualisation purposes) at metre-related frequencies across sessions and conditions. Individual values are shown as circles, with medians and quartiles represented by boxplots. In both groups, neural responses at metre-related frequencies did not differ significantly across sessions or movement conditions, with no significant Session × Movement Condition interactions. Data from African-enculturated participants are reproduced with permission from Guérin et al. (2026).

Similarly, no main effects of condition or session, or their interaction were observed in neural responses from African-enculturated participants (Guérin et al., 2026), again indicating that the amplitude of neural responses at metre frequencies were not enhanced after the movement session in this group.

### Behavioural Responses of African- and European-enculturated Participants

#### Pre- and Post-Movement Sessions

For European-enculturated participants, the ANOVA showed no significant main effect of session, *F*(1, 38) = 0.92, *p* = .344, η^2^_p_ = .02, nor movement condition, *F*(1, 38) = 1.35, *p* = .252, η^2^_p_ = .03 (see Figure 6). The Session × Movement Condition interaction was also non-significant, *F*(1, 38) = 0.83, *p* = .367, η^2^_p_ = .02. Overall, the results indicated that the amplitude of behavioural responses at metre frequencies were not enhanced after vs. before the movement session in the European group. By contrast, behavioural responses in African-enculturated participants were significantly enhanced after the body-movement session, with no significant main effect of condition nor interaction (Guérin et al., 2026).

**Figure 6.**
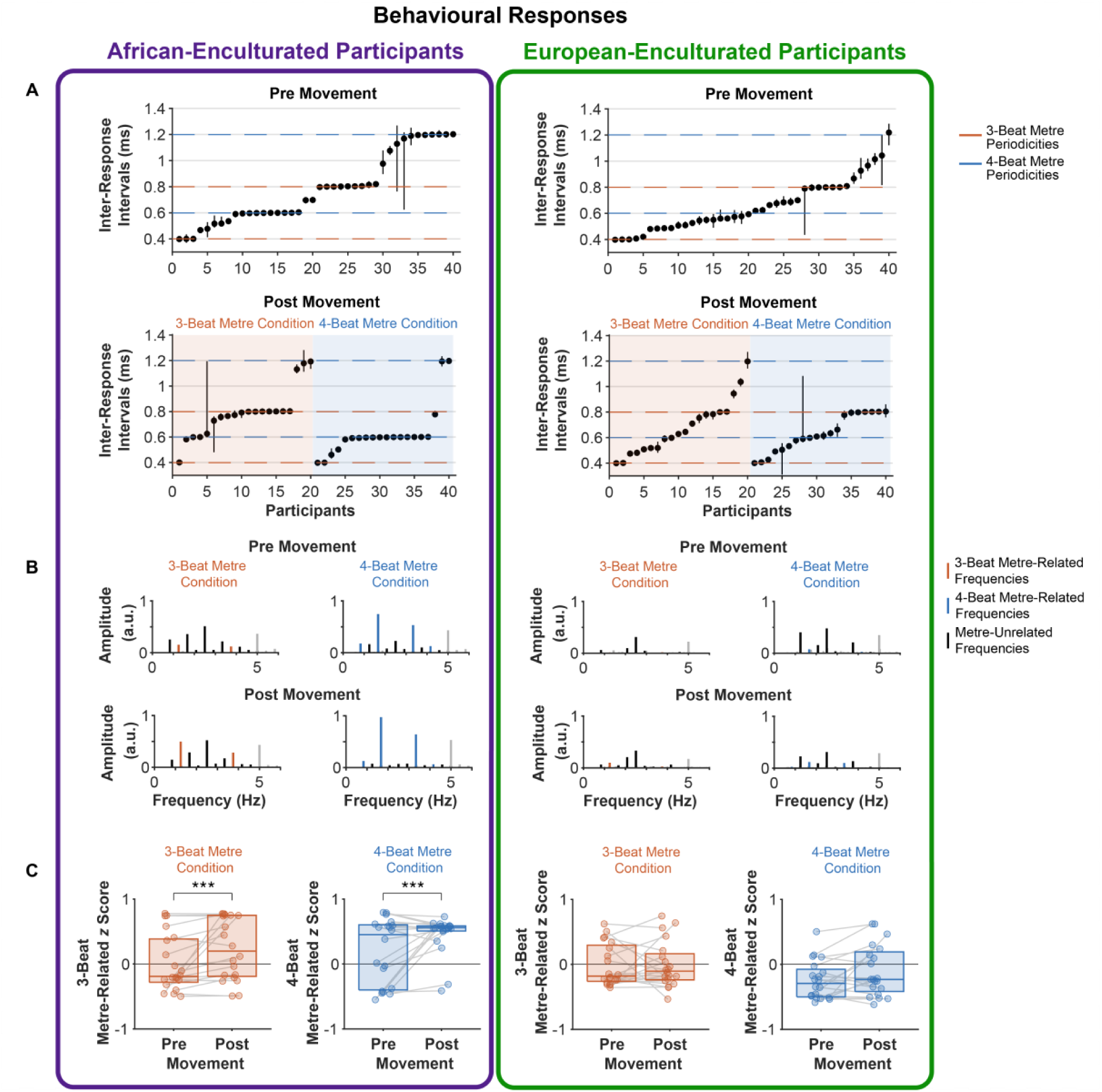
Behavioural Responses during the Pre- and Post-Movement Session. *Note*. Panel A: Inter-response intervals (IRIs) of hand-clapping responses for all participants in both groups before and after the body-movement session. Medians and quartiles are indicated by dots and vertical lines, respectively, and participants were sorted by their median IRI for each session separately. In both sessions, European-enculturated participants appear to struggle more than African-enculturated participants to align their clapping with plausible metre periodicities (coloured horizontal lines). While the body-movement session appears to guide the behaviour of some European-enculturated participants, others remain far from any plausible metre periodicity or persist in producing a three-beat metre even after the body-movement session cueing a four-beat metre. Panel B: For each group, magnitude spectra of clapping responses averaged across participants separately for each session and condition. Three-beat and four-beat metre-related frequencies are highlighted in red and blue, respectively, and metre-unrelated frequencies are highlighted in black. Panel C: For each group, *z* scores (scaled between -1 to 1 for visualisation purposes) at metre-related frequencies across sessions and conditions. Individual values are shown as scatter points, with medians and quartiles represented by boxplots. Overall, behavioural responses at metre-related frequencies were significantly enhanced after the body-movement session in African-enculturated participants, but not in European-enculturated participants. No significant effect of condition or Session × Movement Condition interactions were found in either group. Data from African-enculturated participants are reproduced with permission from Guérin et al. (2026).

#### Learning Accuracy

To assess whether the quality of the body-movement session differed across conditions, we conducted separate independent-samples *t* test on the vector strength of the asynchronies for clapping and stepping responses. The analysis revealed no difference between conditions for either clapping, *t*(38) = 0.23, *p* = .823, Cohen’s *d* = 0.07, or stepping, *t*(36) = -1.02, *p* = .313, Cohen’s *d* = 0.33. Additionally, an independent TOST procedure (raw equivalence bound = 0.01) showed that both *t* tests were non-significant for clapping, t_upper_(38) = 0.19, *p* = .576, t_lower_(38) = 0.26, *p* = .399, and stepping, t_upper_(38) = -1.08, *p* = .143, t_lower_(38) = -1.02, *p* = .842. Although the TOST did not provide evidence for statistical equivalence within the predefined bounds, possibly because the variability in vector strength was relatively large compared with the fixed equivalence bound, the analyses provided no evidence that clapping or stepping accuracy during the body-movement session differed between conditions.

#### Head Movements during EEG recording sessions

The ANOVA conducted to rule out contribution of unintentional head movement to the EEG signal showed no significant main effect of session, *F*(1, 38) = 0.12, *p* = .728, η^2^_p_ < .01, or movement condition, *F*(1, 38) < .01, *p* = .995, η^2^_p_ < .01. The Session × Movement Condition interaction was also non-significant, *F*(1, 38) = .47, *p* = .496, η^2^_p_ = .01. Overall, the results indicate that periodic head movements (a) were not enhanced in the EEG recording session conducted after vs. before the movement session, and (b) were not different between conditions.

### Cross-Cultural Comparison

#### Neural Responses in Pre-Movement Session

The ANOVA showed no significant main effect of group, *F*(1,78) < .01, *p* = .994, η^2^_p_ < .01, or metrical interpretation, *F*(1,78) = 0.18, *p* = .671, η^2^_p_ < .01. The Group × metrical interpretation interaction was also non-significant, *F*(1,78) = 1.32, *p* = .254, η^2^_p_ = .02 (see Figure 7). Additionally, an independent *t* test used to compare the prominence of the culturally congruent metre-related frequencies across groups (i.e., prominence of the four-beat metre-related frequencies in African-enculturated participants vs. three-beat metre-related frequencies in European-enculturated participants) yielded no significant difference, *t*(78) = .36, *p* = .718, Cohen’s *d* = 0.08. Together, these results indicated that the distribution of metre frequencies did not differ between the neural responses of the two groups before the body-movement session, nor did the prominence of the culturally congruent metrical interpretation.

**Figure 7.**
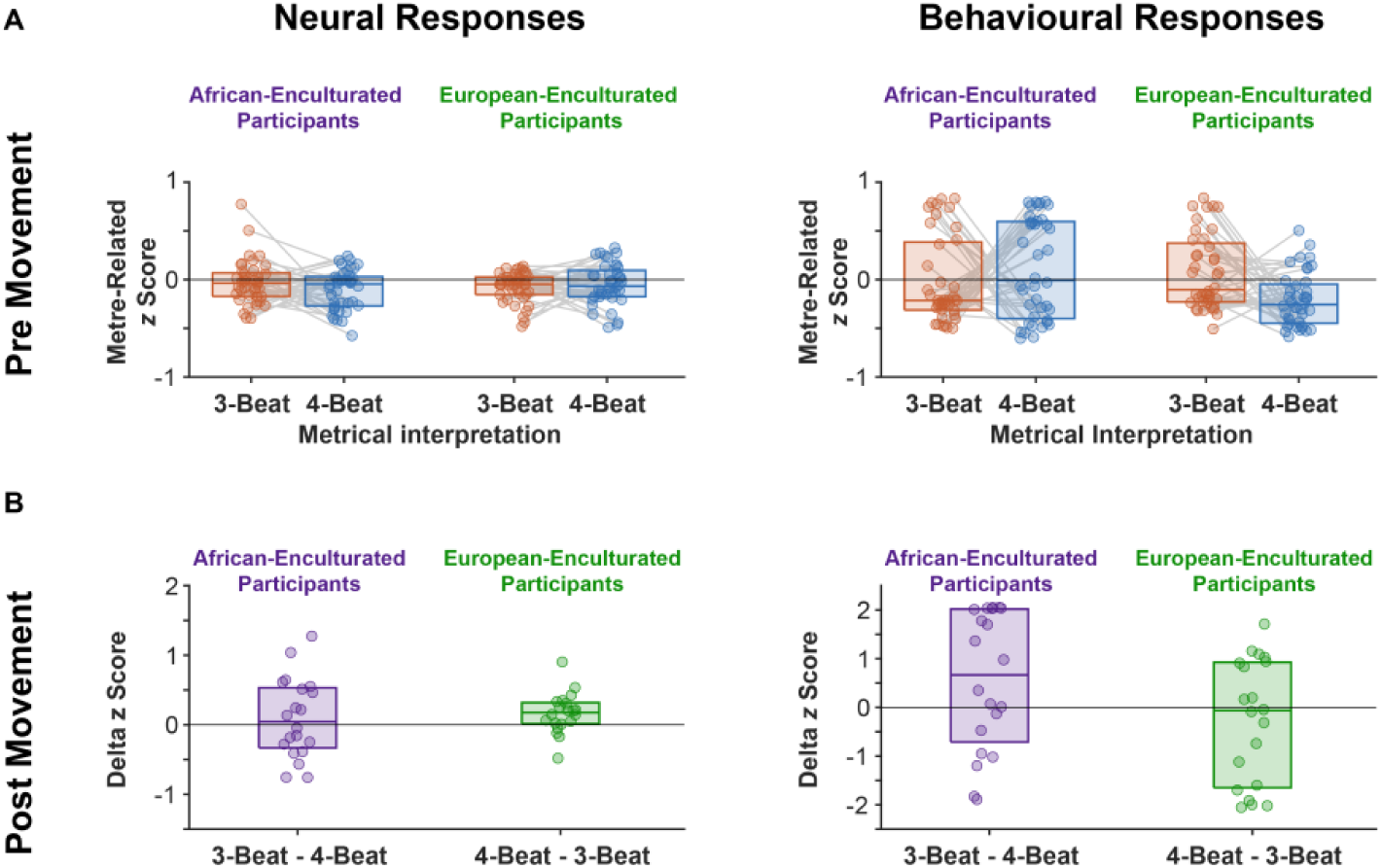
Cross-Cultural Comparison of Responses Recorded Before and After the Body-Movement Session. *Note.* Panel A: For each group, *z* scores (scaled between -1 to 1 for visualisation purposes) for each metrical interpretation in the pre-movement session, shown separately for neural and behavioural responses. Individual values are displayed as scatter points, with medians and quartiles represented by boxplots. Panel B: To investigate participants’ flexibility in their metrical interpretation, Δ_EEG_ were computed as the post-movement difference between the *z* score associated with each group’s less culturally congruent metrical interpretation and their culturally congruent interpretation, shown separately for neural and behavioural responses. Specifically, this corresponds to the four-beat minus three-beat interpretation in European-enculturated participants, and vice versa for African-enculturated participants. Before movement, neural responses did not differ across metrical interpretation or groups, but behavioural responses showed a trend toward a Group × Metrical Interpretation interaction, with European-enculturated participants tending to favour the three-beat over the four-beat metre. After movement, flexibility did not differ significantly between groups for neural responses, but behavioural flexibility tended to be greater in African-enculturated participants, although it did not reach the predefined significance threshold (α = .020).

#### Behavioural Responses in Pre-Movement Session

The ANOVA showed no significant main effect of group, *F*(1,78) = 2.38, *p* = .127, η^2^_p_ = .03, or metrical interpretation, *F*(1,78) = 0.72, *p* = .399, η^2^_p_ = .01. There was a trend toward a significant Group × Metrical Interpretation interaction, although it did not meet the set criteria (α = .020), *F*(1,78) = 4.47, *p* = .038, η^2^_p_ = .05 (see Figure 7). The independent *t* test comparing the prominence of the culturally congruent metre-related frequencies across groups (i.e., four-beat frequencies in African-enculturated participants vs. three-beat frequencies in European-enculturated participants) showed no significant difference, *t*(78) = 0.30, *p* = .768, Cohen’s *d* = 0.07. Overall, these behavioural results show a trend toward different preferred metrical interpretation across groups before the body-movement session, with culturally congruent metrical interpretation being as prominent in African-enculturated as in European-enculturated participants.

#### Neural Responses in Post-Movement Session

To compare the participants’ flexibility in their metrical interpretation following the body-movement session, we computed a difference score by subtracting the metre *z* score associated to each group’s culturally congruent metrical interpretation from the one in their less congruent metrical interpretation. In other words, four-beat *z* scores were subtracted from the three-beat *z* scores in African-enculturated participants, and vice-versa for European-enculturated participants. An independent-samples *t* test conducted on Δ_EEG_ showed no significant difference between groups, *t*(38) = -0.50, *p* = .618, Cohen’s *d* = -0.16 (se Figure 7). Overall, prior movement executed along the culturally less congruent metre did not lead to a larger learning effect in African-enculturated participants compared to European-enculturated participants.

#### Behavioural Responses in Post-Movement Session

The independent-samples *t* test performed on Δ_clapping_ approached significance but did not meet the predefined threshold ( α = .020), *t(*38) = 2.41, *p* = .021, Cohen’s *d* = .76 (see Figure 7). In other words, the results were consistent with larger learning effect of the culturally less congruent metre in African-enculturated participants (i.e., Δ_clapping_ = three-beat minus four-beat) than in European-enculturated (i.e., Δ_clapping_ = four-beat minus three-beat), but this difference narrowly failed to reach the predefined level of statistical significance.

### Supplementary Analyses

#### Learning Accuracy Across Groups

Prior to comparing the clapping and stepping stability across European- and African-enculturated participants, four participants – two in each group – were excluded due to noisy signals. In addition, one outlier was corrected for the clapping vector strength and two for stepping responses (correction with a winsorization procedure). A rank-based inverse normal transformation was then applied to both response types to meet assumptions of normality of residuals. An independent-samples *t* test yielded a significant difference for clapping stability, *t*(78) = 2.92, *p* = .005, Cohen’s *d* = 0.65, with larger vector strengths in the African-enculturated group (*M* = 0.96, *SD* = 0.03) when compared to the European-enculturated group (*M* = 0.94, *SD* = 0.05) with the effect size exceeding the predefined SESOI. However, no significant difference was found for stepping stability, *F*(1,74) = 2.98, *p* = .088, η^2^_p_ = .04. For stepping responses, the independent-samples *t* test showed no significant difference between groups, *t*(74) = 1.73, *p* = .090, Cohen’s *d* = 0.39.

#### Signal To Noise Ratio of Neural Responses Between Groups

In addition to controlling for significant signal-to-noise ratio of neural responses, we compared the signal-to-noise ratio of EEG responses (i.e., *z*_SNR,EEG_) across groups using a repeated measures ANOVA, with group (African vs. European enculturated) as a between-subject factor and session (pre learning vs. post learning) as a within-subject factor to account for the two repeated measurements per participant. After applying a rank-based inverse normal distribution to correct for the distribution of residuals, the ANOVA showed a main effect of group, *F*(1,78) = 30.35, *p* < .001, η^2^_p_ = .28, with larger *z*_SNR,EEG_ in European-enculturated participants (*M* = 2.39, *SD* = 1.02) when compared to African-enculturated participants (*M* = 1.39, *SD* = 0.76, Cohen’s *d* = 1.11 > SESOI). No main effect of session, *F*(1,78) = 2.76, *p* = .101, η^2^_p_ = .03, or Group × Session interaction, *F*(1,78) = 1.94, *p* = .167, η^2^_p_ = .02, was found.

To determine whether this group difference reflected differences in signal or noise, the two components were further analysed separately. For noise, the ANOVA showed no main effect of group, *F*(1,78) = 2.71, *p* = .104, η^2^_p_ = .02, session, *F*(1,78) = 2.18, *p* = .144, η^2^_p_ = .03, or Group × Session interaction, *F*(1,78) = 3.49, *p* = .066, η^2^_p_ = .04. For signal, the ANOVA showed a main effect of group, *F*(1,78) = 38.37, *p* < .001, η^2^_p_ = .33, with larger responses in European-enculturated participants (*M* = 0.24, *SD* = 0.06) compared to African-enculturated participants (*M* = 0.17, *SD* = 0.05, Cohen’s *d* = 1.31 > SESOI). No main effect of session, *F*(1,78) = 0.95, *p* = .333, η^2^_p_ = .01, or Group × Session interaction, *F*(1,78) < 0.01, *p* = .928, η^2^_p_ < .01, was observed.

After applying a rank-based inverse normal distribution to correct for the distribution of residuals, a one-way independent measures ANOVA showed a significant difference between groups, *F*(1,158) = 49.14, *p* < .001, η^2^_p_ = .24, with larger *z*_SNR,EEG_ in European-enculturated participants (*M* = 2.39, *SD* = 1.02) compared to African-enculturated participants (*M* = 1.39, *SD* = 0.76, Cohen’s *d* = 1.11 > SESOI). When looking at the signal and noise separately, the one-way independent measures ANOVAs showed no significant group difference in noise levels, *F*(1,158) = 4.73, *p* = .031, η^2^_p_ = .03 (after correcting one outlier via Winsorisation, and applying a rank-based inverse normal transformation). However, the same analysis on signal levels yielded a significant main effect of group, *F*(1,158) = 69.11, *p* < .001, η^2^_p_ = .30, with larger signal responses in European-enculturated participants (*M* = 0.236, *SD* = .057) than in African-enculturated participants (*M* = 0.168, *SD* = .046, Cohen’s *d* = 1.31 > SESOI).

#### Scaling and Selection of Frequencies of Interest

The original selection of metre-related and metre-unrelated frequencies was determined from both the stimulus spectrum and plausible beat periodicities compatible with each metrical interpretation. As a robustness check, an alternative selection of metre-related frequencies solely based on the period of the learning cues during the body-movement session was also considered (see Supplementary File 4). According to this alternative selection, the three-beat and four-beat metres corresponded to 1.25, 2.50, and 3.75 Hz; and 1.67 and 3.33 Hz, respectively.

For the three-beat metre, the alternative selection better captures clapping at both 400 and 800 ms, as 2.50 Hz corresponds to the fundamental harmonic of the 400 and 800 ms clapping behaviours. In the main analysis, this frequency was treated as metre-unrelated because it represented a harmonic common to both metrical interpretations. In the four-beat metre condition, many participants clapped close to 600 ms, especially after the body-movement session, for which spectral energy mainly concentrates at 1.67 and 3.33 Hz. Including 0.83 and 4.17 Hz in the original selection could therefore attenuate the four-beat metre-related *z* score, despite highly periodic clapping at 600 ms. Therefore, this alternative selection of the frequencies of interest has the advantage of better characterising the participants’ behaviours, yielding metre-related *z* scores that better cover the scaled range, where -1 corresponds to amplitudes solely concentrated at metre-unrelated frequencies and +1 to amplitudes solely concentrated at metre-related frequencies.

Overall, this alternative analysis yielded similar results for European-enculturated participants. However, the cross-cultural comparison showed a significant main effect of group in the neural responses during the pre-movement session. Additionally, in the pre-movement behavioural responses, the close-to-significant Group × Metrical Interpretation interaction (*p* = .038 with α = .020 in the main analysis), reached significance in the alternative analysis, with larger three-beat responses in the European-enculturated participants.

Another supplementary analysis was conducted to address differences in the theoretical range of the *z* score across conditions. Because the number of metre-related frequencies differed between the two conditions, the *z* score values used in the registered statistical analyses could range between different values for the two metrical interpretations (from -1.90 to +1.90 for the three-beat metre condition, but only from -1.16 to +1.16 for the four-beat metre condition). Although this difference was already accounted for in the scaled *z* scores displayed in the figures (see Figure 5–7), it could affect statistical comparisons based on the non-scaled values. These additional statistical tests, for both the registered selection of frequencies of interest and the alternative selection based on the learning cues, are detailed in Supplementary File 5.

Overall, scaled *z* score values largely corroborated the results obtained across the preregistered selection of frequencies and the selection based on the learning cues. Compared to the selection based on the learning cues, the pre-movement behavioural Group × Metrical Interpretation interaction showed larger three-beat metre-related responses at baseline in European-enculturated participants.

## Discussion

The aim of this programmatic registered report was to examine the interplay between culture and movement in the plasticity of rhythm perception. We found a behavioural tendency toward a specific metrical interpretation in European-enculturated participants (i.e., three-beat metre), whereas, in contrast, African-enculturated participants flexibly engaged with the two plausible metrical interpretations allowed by the rhythmic input, and benefited more from short-term movement-based learning. These behavioural patterns, however, were not reflected in the neural responses. Together, these results highlight the importance of integrating cultural diversity into theoretical frameworks of human cognition. They also support the view that rhythm perception emerges from the interaction between shared perceptual mechanisms and culture-specific experience.

### Cross-Cultural Differences in Metre Perception

Historically, research in music psychology and cognitive neuroscience has predominantly relied on samples drawn from Western, Educated, Industrialized, Rich, and Democratic (WEIRD) societies (Henrich et al., 2010; Jacoby et al., 2020). Although findings derived from such samples have often been assumed to generalize broadly, recent cross-cultural studies have challenged this view (Hannon & Trehub, 2005; Polak et al., 2018; Savage et al., 2015). Accordingly, features of rhythm perception and production that are believed to be universal across the globe – such as the use of isochronous pulses (Polak, 2021), the attraction to small integer ratios (Jacoby et al., 2024), or the binary bias (Brochard et al., 2003; Parncutt, 1994; Stupacher et al., 2026) – have shown important disparities across populations.

#### Challenging the Universality of the Binary Bias

The binary bias refers to the tendency to group rhythmic events into binary structures rather than ternary ones, a phenomenon widely reported in Western individuals and often interpreted as reflecting a general constraint of the architecture of human cognitive system (Bååth, 2015; Bolton, 1894; Brochard et al., 2003; Parncutt, 1994). The present study observed a trend consistent with this preference across the different analysis approaches (all *p*s ≤ .038, with α set at .020, see Supplementary Files 4 and 5). That is, European-enculturated participants tend to show larger bias toward binary grouping (i.e., three-beat metre) than ternary grouping (i.e., four-beat metre) in the behavioural responses, in line with previous findings (Bergeson & Trehub, 2006; Brochard et al., 2003; Celma-Miralles et al., 2021; Drake & Bertrand, 2001; Flaten et al., 2026; Jacoby et al., 2024; Large & Snyder, 2009).

However, this binary grouping bias was not observed in African-enculturated participants. Instead, their behavioural responses were distributed across both three- and four-beat metres, with a slight bias toward the four-beat metre (see Figure 6). In other words, rather than a consistent binary grouping across participants, the African-enculturated group appeared to flexibly engage with both metrical interpretations. Overall, the convergence toward a binary grouping bias in European-enculturated participants, alongside its absence – or opposite directionality – in African-enculturated participants, challenges the notion that binary grouping reflects a *universal* feature of human rhythm processing. Instead, these findings highlight the culture-driven plasticity of metre perception.

How to explain this cross-cultural difference? One possibility is that African-enculturated participants also exhibit a binary bias, but that this bias is expressed through subdivision of the slowest metric pulses rather than through grouping of the fastest pulses. Beat inference would thus begin with perceiving a cycle periodicity, that is then subdivided into two or four beats, with ternary subdivisions emerging as a consequence of this operation rather than from an independent grouping preference. The difference between African and European individuals could therefore be understood not as reflecting the presence vs. absence of a binary bias, but rather as a difference in *how* this bias operates within the metrical organisation: by parsing the slowest metric pulse into faster units vs. grouping fast pulses into slower units. This interpretation is consistent with the observation that West/Central African repertoires predominantly subdivide metric cycles into two, four, or eight beats, in line with the assumption of a binary *subdivision* bias, irrespective of whether fast pulses are grouped in twos, threes, fours, or sixes (Polak 2010; 2021; Polak & London, 2014; Locke, 1982; Agawu, 2006; Burns, 2010; Gerstin, 2017).

This interpretation of a binary bias “turned upside down” depending on culture could point towards a distinctive temporal anchor for the construction of metre, with African-enculturated individuals relying on the slowest metric pulse for beat inference, as opposed to European-enculturated individuals for whom the fastest metric pulse would instead typically play that anchor role. This hypothesis is supported by several features specific to West/Central African, and more broadly Afro-diasporic musical repertoires, thereby providing a concrete bridge between perception (here, beat perception) and culture (here, experience with specific music-cultural practices). First, pattern repetition is a hallmark of these African music repertoires (see e.g., the central role of timelines and ostinatos; Agawu, 2006). This pattern repetition may thus provide enculturated participants with a direct, prominent cue to the slowest metric pulse that can be used as a temporal anchor or backbone for beat inference. Moreover, the dense and complex phrasing produced at the faster metric pulses through the extensive use of polyrhythms (Agawu, 2016; Benadon, 2020), as well as the use of recursive non-isochronous subdivisions (see Polak, 2010) in musical practices from West and Central Africa, may further encourage listeners to consider the slowest metric pulse cued by the familiar, repeated rhythmic figures as a key anchor. Finally, focusing on the slowest rather than fastest metric pulse may provide a more robust anchor in those African music and dance contexts, where either stable but extremely rapid tempos or substantial tempo increases over the course of a performance push the fastest metric pulse towards the perceptual limit (Polak, 2010, 2017). Hence, these ethnographic observations, combined with the results of the present study, suggest that African-enculturated participants may adopt an approach to rhythm perception that is anchored in slower metric pulse for beat inference, as it has also been proposed in the context of other music-cultural practices (e.g., music traditions from Norway; Kivfte, 2007).

Future research comparing how the degree of pattern repetition affects beat inference in cultural groups similar to those tested here could provide further empirical insight into this hypothesis (see e.g., Coulon et al., 2026, for an example of experimental design manipulating the degree of pattern repetition to investigate the effect on beat inference). That is, beat inference might be significantly impeded in African-enculturated participants when stimulated with weakly periodic rhythms that lack a repeating pattern, thereby providing insight into the mechanisms underlying the cultural plasticity of the binary bias. Taken together, these consideration extend beyond the specific case of beat inference and highlight how combining ethnographic observations and experimental evidence can help clarify how culture-driven plasticity shapes perceptual processes: by identifying the features used to associate a stimulus with a perceptual representation, examining how this association differs across cultural groups, and relating this variability to the corresponding cultural practices (Polak et al., 2026).

#### Greater Metrical Flexibility in African-Enculturated Participants

In the present study, only African-enculturated participants have displayed a short-term movement-based learning effect on their behavioural responses (see also Guérin et al., 2026). Crucially, this significant learning effect occurred in both the culturally congruent (i.e., four-beat metre) and less congruent (i.e., three-beat metre) conditions. Additionally, cross-cultural comparison of the behavioural responses obtained after the body-movement session showed a close-to-significant difference between groups (*p* = .021, with alpha set at .020), suggesting greater flexibility of African-enculturated participants towards adopting their less congruent metrical interpretation.

These results are consistent with the dynamic switching to alternative metrical interpretations produced as playful allusion in music repertoires from West- and Central-African countries. In these music practices, the audience often actively engages with the music through clapping, stepping, or dancing throughout the performance (Polak, 2026; Polak & Doumbia, 2022). While clapping and stepping behaviours often serve to cue or reinforce the beat, typically organised in a four-beat metre, they also often involve the production of so-called “cross-rhythms” (Locke, 1982). These cross-rhythms are combinations of rhythmic patterns whose periodicities partly counters the four-beat pulse and alludes to alternative interpretations, such as a three-beat or six-beat pulse, leading to intricate polyrhythmic structures (Agawu, 2016). In doing so, these repertoires commonly exploit the metrical malleability inherent to these rhythmic structures. That is, timelines such as the stimulus used in the present study and as primarily found in African and African-derived dance music traditions (Agawu, 2006; Locke, 1982; Temperley, 2000) are often based on a 12-unit grid, allowing multiple metrical interpretations as they can be subdivided according to 2, 3, 4, or 6 beats. By selectively sounding or accentuating certain metric positions during a performance, musicians may thus influence the perceived metre (Benadon, 2020), challenging the listener’s sense of temporal regularity and enriching the aesthetic experience. In the context of these perspectives on culture-specific rhythm production and theorisation, the results of the current study, combined with these ethnographic observations, suggest that enculturation does not only bias preferred metrical interpretations but also shapes the flexibility with which alternative temporal references can be perceived and adopted. Thus, the African-enculturated participants in the present study may have benefited from greater metrical flexibility when compared to the narrower range of metric options that the European-enculturated participants had at their disposal.

#### Operationalising Culture

In the two studies forming this programmatic registered report, the selection of the stimulus and participant samples was designed to achieve cultural congruency between the timeline pattern and the African-enculturated participants recruited from the West and Central African diaspora in Brussels (Belgium), while ensuring a lower degree of rhythm familiarity in the European-enculturated group. Demographic ratings were consistent with these expectations, suggesting that African-enculturated participants were generally more familiar with the timeline, and could potentially rely on learned rhythm–metre associations. However, contrary to our initial prediction based on ethnomusicological work (Benadon, 2020; Blacking, 1967; Locke, 1982), African-enculturated participants did not show a strict predominance of the four-beat metre in the baseline, pre-movement session.

Although this effect can be partially explained by the overall greater malleability of metrical interpretations observed in the African repertoires as detailed above, other possible factors may have contributed. First, the use of a decontextualised version of the timeline (presented in a laboratory context with culturally unspecific timbre) may have impeded culture-specific rhythm–metre associations to emerge. Another explanation may reside in the recruitment criteria used to sample participants from the African diaspora, without explicitly assessing their degree of participation in relevant cultural practices. Accordingly, several studies have shown that university students, which constituted part of the cohort here, tend to underrepresent cultural variation (Jacoby et al., 2024; Jakubowski et al., 2022; Yates et al, 2017). Additionally, while recruiting expert musicians and dancers might ensure higher degree of participation in the relevant music-cultural practices, these were excluded from the current study to minimise potential ceiling effects and maximise the effect of short-term learning through body movement. Consequently, it could be speculated that musicians and dancers with greater specific experience with African repertoires might exhibit stronger propensity toward the culturally congruent metre than observed with the sample tested here.

This issue raises a fundamental question of how to conceptualise culture in psychology and neuroscience research. In the field of rhythm perception, there has recently been a growing interest in modelling cultural plasticity; yet, most models remained relatively unspecific regarding the actual nature of the cultural experience required to learn such rhythm–metre association (Kaplan et al., 2022; Tichko & Large, 2019; van der Weij et al., 2017). Moreover, recent cross-cultural and theoretical work (Jacoby et al., 2024; Polak et al., 2026; Yates et al., 2017; Jakubowski et al., 2022) has led to important advances in understanding how culture should be operationalised, particularly regarding stimulus design and participant sampling. Importantly, a recent theoretical proposal suggests conceptualising culture not as a fixed attribute of individuals, but in terms of communities of practice (Polak et al., 2026). Specifically, through repeated cultural experience, the perceptual system of individuals becomes increasingly tuned to the socially relevant features of the environment, enabling in return to contribute to this environment through participation in collective cultural practices (Polak et al., 2026). Crucially, this framing of culture highlights the importance of active participation in culturally situated practices for the development and learning of such perceptual traits. Culture may therefore be more appropriately conceptualised as communities of learning and practice rather than through fixed geographical or demographic boundaries (Polak et al., 2026). Future research testing similar designs as used in the present study could help to move forward this hypothesis by comparing cultural groups recruited based on explicit assessment of their degree of participation in relevant cultural practices rather than proxy criteria such as parents’ or childhood country of residence.

Beyond the operationalisation of culture, another challenge in cross-cultural neuroimaging research is the difficulty of achieving comparable signal-to-noise levels across groups. For EEG studies in particular, electrode–scalp contact with certain hairstyles might represent a challenge (Choy et al., 2021), which has led participants with curly hair, braids or cornrows – more prevalent among individuals of African origins (Loussouarn et al., 2007; Takahashi, 2019) – to be often excluded from experiments, thereby contributing to an underrepresentation of these populations in neuroscience research. Although great care was taken during EEG preparation, a reduced overall signal amplitude was observed, across both metre-related and metre-unrelated frequencies. Because our analyses relied on contrasts between these two sets of frequencies, this lower signal amplitude is not expected to substantially affect the main results, yet such signal attenuation may become challenging for cross-cultural studies relying on alternative analytical approaches. While several engineering approaches have been proposed to address this EEG contact issue, they remain difficult to implement in practice and are not yet broadly adopted (Etienne et al., 2020; Casson, 2019; Sun et al., 2012).

#### Short-Term Movement-Based Learning Effect in African, But Not European, Participants

African-enculturated participants showed significant learning during the short-term body movement session, as assessed based on their enhanced metre-related behavioural responses following the body-movement session (Guérin et al., 2026). The learning effect in the African group may have been facilitated by prior experience with stimulus features that are common in African repertoires, including familiarity with repeated, weakly periodic rhythmic patterns and, possibly, recognition of the pattern used here (i.e., the 2:2:1:2:2:2:1 timeline) as a specific entity of these repertoires. This familiarity with specific features of the stimuli may have further interacted with prior experience in engaging with such socially relevant rhythmic features through body movement such as clapping or stepping as produced in the current study. Compared with Western societies, many sub-Saharan African cultures place greater emphasis on music-making and dance as an integral component of everyday social life (Nketia, 1974; Hanna, 1973; Nannyonga-Tamusuza, 2015). Such cultural experience may have facilitated short-term learning effect through body movement, when combined with rhythmic stimuli whose features could be associated with specific cultural context. In contrast, European-enculturated participants did not show any significant learning effect. This might be due to their less accurate synchronisation of stepping and clapping movements to the metric cue during the learning session, when compared to the African group. This difference in synchronisation is also consistent with lower ease ratings and a trend towards a weaker familiarity with the rhythmic pattern in European-enculturated participants.

In the present study, the aim behind using such whole-body movement was to foster short-term learning by combining multiple sources of information, including motor planning, auditory, somatosensory, and vestibular cues. However, the requirement to synchronise whole-body movements with acoustic cues may also have increased task demands, compared with other possible types of learning such as those based on auditory-only metric cues as used successfully in previous work (Flaten et al., 2026). That is, participants may have primarily allocated attentional resources toward synchronising their movements with the metric cues, potentially at the expense of integrating these cues with the rhythmic pattern itself to establish a sustained rhythm–metre association. Future studies using the same analytical approach and experimental design, but operationalizing the short-term learning session using other types of training (e.g., auditory-only or audio-visual training), may help disentangle the respective contributions of perceptual, attentional, executive, and sensorimotor processes in perceptual plasticity of rhythm. Importantly, the present study highlights the multifaceted nature of learning and plasticity, where the ability for short-term learning is intrinsically entangled with cultural experience.

### Discrepancy Between Behavioural and Neural Measures

While behavioural studies constitute most of the research on rhythm perception, comparing behavioural and neural measures provides key insight on automatic internal representation of rhythm and its plasticity (Lenc et al., 2021; Chemin et al., 2014). However, in contrast with previous work (Chemin et al., 2014) and with the positive behavioural effects found in the current study, the neural responses did not show significant effects of short-term learning or culture. This absence of effect could be driven by several factors.

A first methodological consideration pertains to the statistical power and sensitivity of the present study. The sample size was determined via an a priori power analysis targeting 90% power (at α = .020) to detect the effect sizes reported by Chemin et al. (2014; d = 1.53–1.77 for main effects, and f = 0.89 for the interaction; see Table 1). In addition, the SESOI was estimated at dSESOI = 0.47 using a small telescopes approach (Derosière et al., 2014). Although the study was adequately powered to detect the effects anticipated on the basis of previous findings, its sensitivity to smaller effects may have been more limited. Accordingly, the absence of significant EEG effects does not rule out smaller movement priming effects, including those at or slightly above the registered SESOI.

However, the absence of meter-related transformation in neural activity obtained in the present study could partly be due to the weak periodicities corresponding to either metrical interpretation in the stimulus used here, which is in contrast with the stimulus used in Chemin et al. (2014; see Figure 2). That is, the transformation of such weakly periodic rhythms into a neural representation with prominent metre-related frequencies may rely on a network of brain areas extending from primary sensory cortices to higher-level associative areas, with a particularly important enhancement of meter-related frequencies in the latter (Lenc et al. 2026; Nozaradan et al., 2016). As a result, these changes of neural activity in higher-level associative areas may be particularly hard to detect using scalp EEG due to their lower amplitude as compared to the concomitantly produced activity in primary sensory cortices.

In addition, the task difference between behavioural and neural recording (i.e., active engagement with the production of periodic movement vs. static passive listening, respectively) may have further contributed to the discrepancy between both measures in African-enculturated participants. Moving the body periodically may indeed engage specific processes such as attention (for compliance to the instructed movement task) and self-entrainment (through sensory feedback generated by one’s own actions; Cannon, 2025; Su & Pöppel, 2012), that might yield different representations of the perceived meter, either qualitatively or quantitatively. Such self-entrainment to the meter is typically observed in musicians tapping the beat with their foot or swaying their body while playing music (Beaudoin, 2021).

Finally, and related to the previous points, a recent multi-lab replication of a seminal frequency-tagging study (Nozaradan et al., 2011; Nave et al., 2026) proposed that the absence of effect in neural responses could be attributed to a low statistical power of the frequency-tagging approach to capture meter-related neural processes, thus calling for larger sample sizes. However, this raises questions about the extent to which an absence of effect in a particular experimental design may directly transfer to other designs. A fruitful way to go around this issue could be to unpack the ability to detect an effect into factors such as the experimental task (e.g., mental imagery during static listening, sensorimotor synchronisation to the rhythmic stimulus, or orthogonal task), the stimulus properties (e.g., strongly or weakly periodic rhythms), the recording techniques with their specific constraints in capturing responses beyond primary sensory activity (e.g., scalp or intracerebral EEG, magnetoencephalography), or the quality of the recorded data (e.g., electrophysiological responses with comparable signal-to-noise ratio or not), providing nuances on how these combined factors contribute to the sensitivity of a study. Here for example, the fact that positive effects were captured using the frequency-tagging approach in the behavioural but not neural responses indicates that a combination of these factors – but not the analytical approach per se – may explain the discrepant results between neural and behavioural responses. Future research using a similar approach combined with (i) rhythms containing more prominent periodicity, (ii) recording techniques with higher spatial resolution, or (iii) learning conditions involving different sensory modalities could provide critical insights into the mechanisms and brain network supporting movement- and culture-driven plasticity in metre perception.

## Conclusion

In recent years, the growing number of cross-cultural studies in rhythm perception has increasingly challenged the assumption that findings obtained in WEIRD populations necessarily reflect universal mechanisms of human cognition. In line with this, the present programmatic registered report further supports the view that perceptual biases commonly described as general properties of rhythm cognition may depend on the cultural contexts in which perceptual systems develop and operate. Cross-cultural research is therefore critical for distinguishing species-typical features of rhythm cognition from perceptual plasticity shaped by communities of learning and practice.

## Supporting information

Instructions and Questionnaires

Pilot Data

Linear Mixed Models Results

Selection of Frequencies of Interest Based on the Learning Cues

Compression Effect Analyses

## Author Note

The study data and codes are shared openly as part of the publication of the article. The study received financial support from the European Research Council (ref. 801872 and 101228872). The authors have no competing financial interests to declare. The ethics committee of the Université Catholique de Louvain, Belgium, approved the proposed study (ref. 2018-353).

