## Supplementary material for "Plasticity in Musical Beat Processing Driven by Body Movement and Culture": Selection of Frequencies of Interest Based on the Learning Cues

### Supplementary Information File 4: Selection of Frequencies of Interest Based on the Learning Cues

#### Rationale

The original selection of metre-related frequencies was based on the plausible beat periodicities to which participants could clap to (see ‘Sound Analysis’ section in the Methods of the main manuscript). However, the 2.5 Hz had to be dismissed, as it represented a harmonic common to both metrical interpretations (i.e., first and second harmonics in the three- and four-beat metres, respectively). Consequently, several participants (three African-enculturated participants and five European-enculturated participants) who steadily clapped at 400 ms (that is, 2.5 Hz, corresponding to a three-beat metrical interpretation) were yet attributed a relatively low metre $z$ score due to the spectral energy being concentrated around the 2.5 Hz bin. To control for this possible methodological confound, an alternative selection of metre-related frequencies was also considered, based on the learning cues during the body-movement session (i.e., cue at 800 ms and 600 ms for the three-beat metre and the four-beat metre condition, respectively). In the three-beat condition, this selection identifies 1.25 Hz (i.e., 1/0.8 s) and its harmonics as metre-related, while 1.66 Hz (i.e., 1/0.6 s) and its harmonic are considered metre-unrelated; the converse applies to the four-beat condition.

#### EEG Responses of African- and European-Enculturated Participants

In European-enculturated participants, the repeated-measures (RM) ANOVA showed a main effect of session $F(1, 38) = 6.44$, $p = .015$, $\eta^2_p = .15$ with larger metre-related responses in the post-movement session (M = -0.264, SD = .248) compared to the pre-movement session (M = -0.407, SD = .242, $d = 0.4$) but its effect size (i.e., Cohen’s $d$) did not reach the smallest effect size of interest (SESOI = 0.47). Additionally, the RM ANOVA showed an absence of effect of movement condition, $F(1, 38) = 0.16$, $p = .696$, $\eta^2_p < .01$ (see Figure S4.1). The Session

× Movement Condition interaction was also non-significant, $F(1, 38) = 1.19$, $p = .283$, $\eta^2_p = .03$. Overall, this alternative analysis thus goes in line with the main analysis. In African-enculturated participants, the RM ANOVA showed no significant main effect of session, $F(1, 38) = 0.92$, $p = .344$, $\eta^2p = .02$, or movement condition, $F(1, 38) = 0.69$, $p = .411$, $\eta^2p = .02$. The Session × Movement Condition interaction was also non-significant, $F(1, 38) = 0.25$, $p = .618$, $\eta^2p < .01$. These results were identical to those obtained with the original selection of frequencies of interest.

**Figure S4.1**

*Neural Responses during the Pre- and Post-Movement Session*

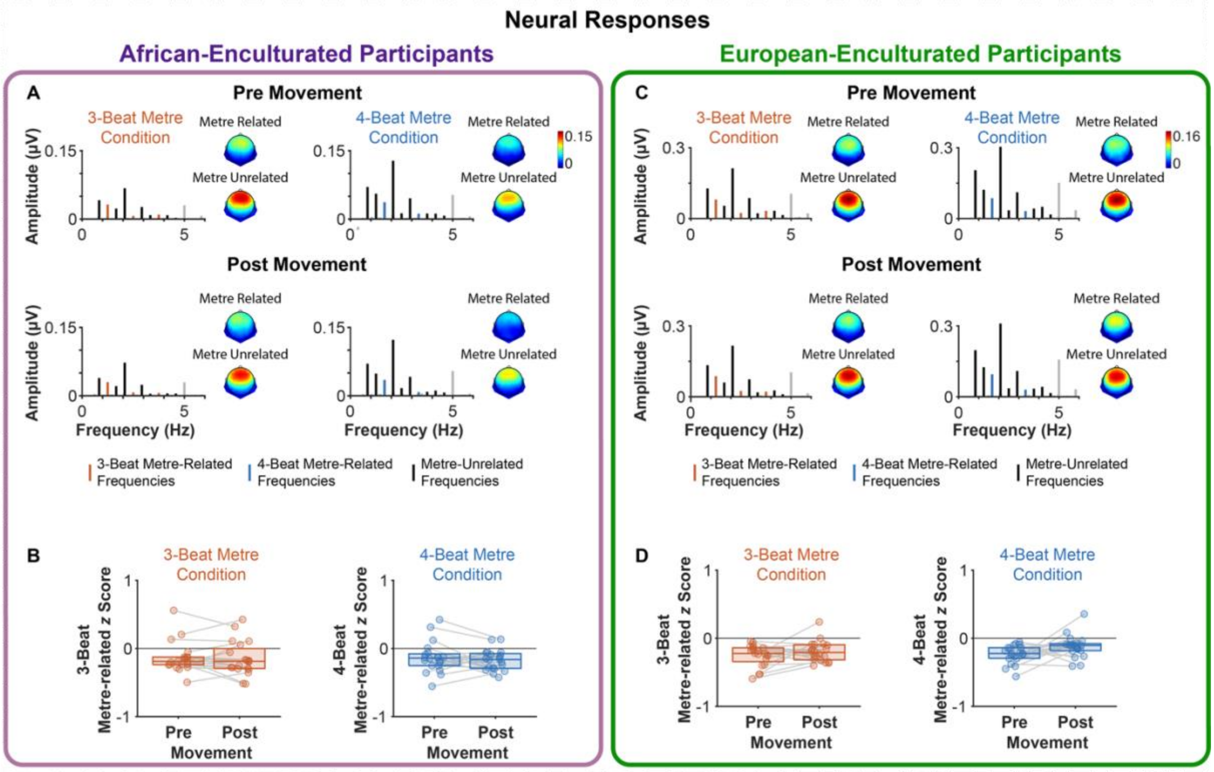


*Note.* Panel A & C: For each group, magnitude spectra of neural responses averaged across participants for both sessions and conditions. Three-beat– and four-beat related frequencies are highlighted in red and blue, respectively, and metre-unrelated frequencies are shown in black. Frequency-domain responses were merged across conditions in the pre-movement session, as experimental conditions only differed during the body-movement session. Panel B & D: For each group, normalised $z$ scores (i.e., range of -1 to +1) at metre-related frequencies across sessions and conditions. Individual values are shown as scatter points, with medians and quartiles represented by boxplots. In African-enculturated participants, metre-related neural responses did not differ significantly between sessions or movement conditions, and no interaction was observed. In European-enculturated participants, metre-related neural responses were larger after the body-movement session, although the effect did not reach the predefined SESOI, with no effect of movement condition or session × movement condition interaction. Data from African-enculturated participants are reproduced from Guérin et al., 2026, with permission.

#### Behavioural Responses of African- and European-enculturated Participants

Similarly to the results obtained with the original selection of frequencies of interest, the RM ANOVA in European-enculturated participants showed no significant main effect of session $F(1, 38) = 3.12$, $p = .085$, $\eta^2_p = .08$, or movement condition, $F(1, 38) = 2.48$, $p = .124$, $\eta^2_p = .06$. The Session × Movement Condition interaction was also non-significant, $F(1, 38) = 1.81$, $p = .187$, $\eta^2_p = .05$. In African-enculturated participants, compared to the original analysis, the RM ANOVA did not show a significant main effect of session anymore, $F(1, 38) = 5.41$, $p = .026$, $\eta^2p = .12$, according to the predefined $\alpha = .02$. However, there was a significant main effect of movement condition, $F(1, 38) = 7.17$, $p = .011$, $\eta^2p = .16$, with larger metre-related responses in the four-beat condition ($M = 1.00$, $SD = 0.96$) than in the three-beat condition ($M = 0.38$, $SD = 0.77$, $d = 0.71 >$ SESOI). The Session × Movement Condition interaction was non-significant, $F(1, 38) = 1.14$, $p = .291$, $\eta^2p = .03$.

**Figure S4.2**

*Behavioural Responses during the Pre- and Post-Movement Session*

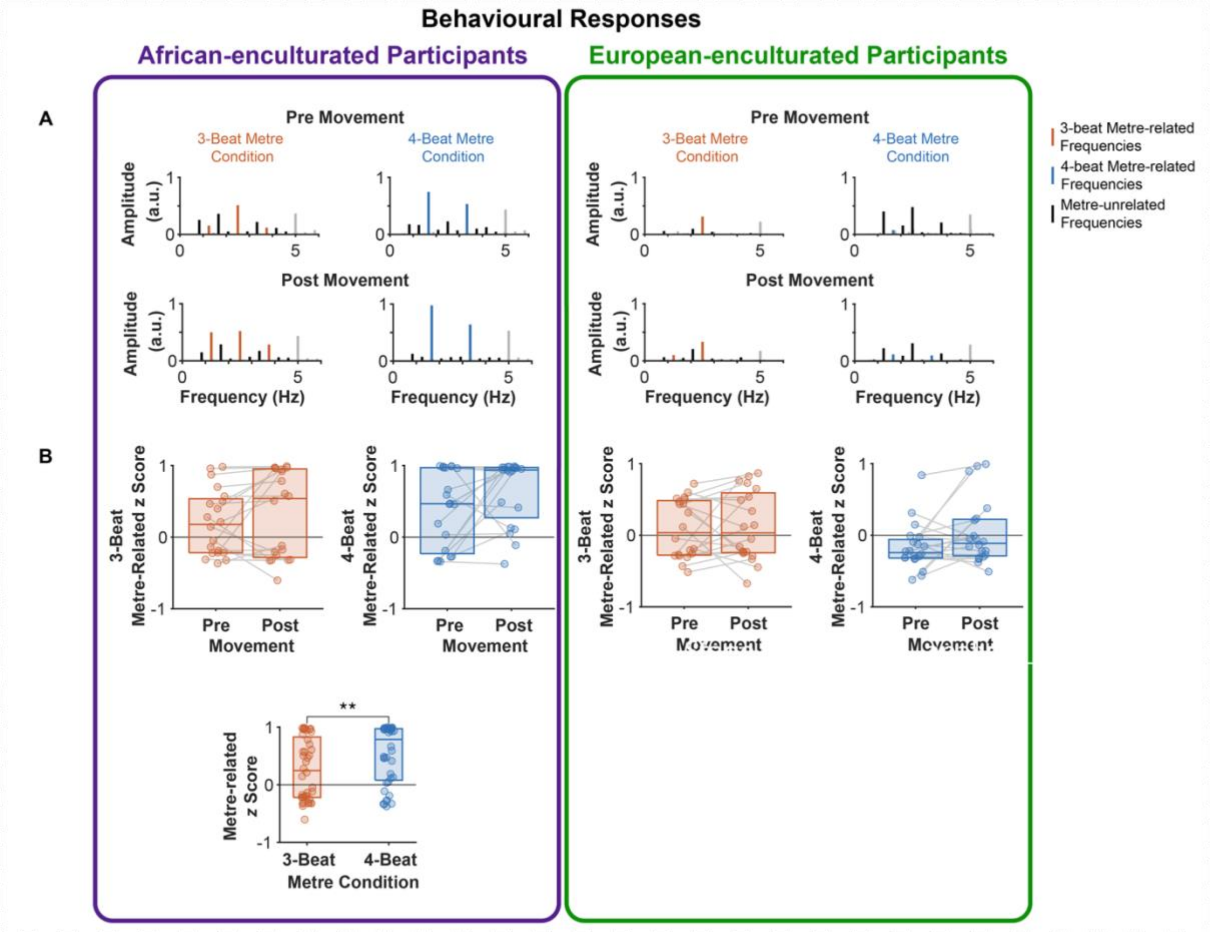



*Note.* Panel A: For each group, magnitude spectra of clapping responses averaged across participants for both sessions and conditions. Three-beat and four-beat metre-related frequencies are highlighted in red and blue, respectively, and metre-unrelated frequencies are highlighted in black. Note that IRIs and the magnitude spectra from all participants were merged across conditions in the pre-movement session as experimental conditions only differed in the body-movement session. Panel B: For each group, normalised $z$ scores (i.e., range of -1 to +1) at metre-related frequencies across sessions and conditions. For African-enculturated participants, sessions are pooled together in order to show the significant effect of condition. Individual values are shown as scatter points, with medians and quartiles represented by boxplots. $^{**}p < .02$. In African-enculturated participants, metre-related behavioural responses were larger in the four-beat than in the three-beat condition, while no significant session effect or session × movement condition interaction was observed. In European-enculturated participants, behavioural responses did not differ between sessions or movement conditions, and no interaction was observed. Data from African-enculturated participants are reproduced from Guérin et al., 2025, with permission.

##### ***Cross-cultural Analysis - Neural Responses in Pre-Movement Session***

In contrast with the original analysis, the RM ANOVA based on the alternative selection of frequencies of interest showed a significant main effect of group, $F(1,78) = 21.98$, $p < .001$, $\eta^2_p = .22$, with larger metre-related neural responses in European-enculturated participants (M = -0.272, SD = .276) than in African-enculturated participants (M = -0.414, SD = .243, $d = .54$, above the smallest effect size of interest). There was no main effect of metrical interpretation, $F(1,78) = 2.38$, $p = .127$, $\eta^2_p = .03$, or Group × Metrical Interpretation interaction, $F(1,78) = .332$, $p = .566$, $\eta^2_p < .01$. The *t* test used to compare the prominence of the culturally congruent metre-related frequencies across groups yielded no difference, $t(78) = 1.17$, $p = .247$, *Cohen’s* $d = .26$.

##### ***Cross-cultural Analysis - Behavioural Responses in Pre-Movement Session***

The RM ANOVA showed no main effect of metrical interpretation, $F(1,78) = .53$, $p = .469$, $\eta^2_p < .01$, but a significant main effect of group, $F(1,78) = 18.56$, $p < .001$, $\eta^2_p = .19$, with larger metre-related behavioural responses in African-enculturated participants (M = 0.31, SD = 0.85) compared to European-enculturated participants (M = $-7 \text{ x } 10^{-4}$, SD = 0.69, $d = 0.41$). Although statistically significant, the effect size (i.e., Cohen’s *d*) did not reach the smallest effect size of interest (SESOI = 0.47). Importantly, the analysis showed a significant Group × Metrical Interpretation interaction, $F(1,78) = 8.85$, $p = .004$, $\eta^2_p = .10$. Post-hoc pairwise comparisons were conducted to further examine the Group × Metrical Interpretation interaction, testing the effect of metrical interpretation separately within each group (Bonferroni-corrected). The difference between metrical interpretations was not significant in African-enculturated participants, $t(78) = 1.36$, $p = .182$, $d = .21$, whereas it was significant in European-enculturated participants, $t(78) = 3.29$, $p = .002$, $d = .52$, with larger three-beat metre-related responses ($\text{M} = 0.27$, $\text{SD} = 0.68$) than four-beat metre-related responses ($\text{M} = -0.28$, $\text{SD} = 0.59$). Additionally, the t test comparing the prominence of four-beat metre-related frequencies in African-enculturated participants with that of three-beat metre-related frequencies in European-enculturated participants revealed no significant difference, $\text{t}(78) = 0.82$, $\text{p} = .415$, $\text{d} = 0.18$.

While the Group × Metrical Interpretation interaction was close to significance in the preregistered analysis, it reached significance in the current analysis, where frequencies of interest were selected based on the learning cues. The higher prominence of three-beat metre in behavioural responses prior to the movement session is consistent with the hypothesis of a binary bias in European-enculturated participants (see discussion section of the manuscript).

##### ***Cross-cultural Analysis - Neural Responses in Post-Movement Session***

To compare the participants’ flexibility in their metrical interpretation following the body-movement session, an independent-samples *t* test conducted on the difference between each group’s least and most culturally congruent metrical interpretation showed no main effect of group, $t(38) = 0.05$, $p = .959$, Cohen’s $d = 0.016$.

##### ***Cross-cultural Analysis - Behavioural Responses in Post-Movement Session***

A similar independent-samples *t* test conducted on behavioural responses yielded no main effect of group, $t(38) = 1.37$, $p = .178$, Cohen’s $d = 0.43$. These last two results on neural and behavioural responses further confirm those obtained with the original selection of frequencies of interest.

**Figure S4.3**

*Cross-Cultural Comparison Before and After the Body-Movement Session*

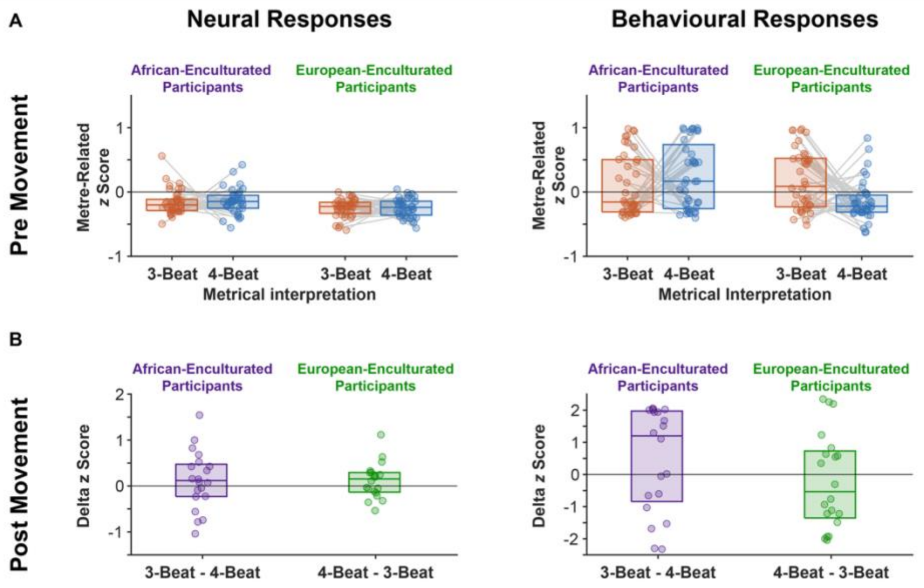


*Note.* Panel A: For each group, normalised $z$ scores (i.e., range of -1 to 1) for each metrical interpretation in the pre-movement session, shown separately for neural and behavioural responses. Individual values are displayed as scatter points, with medians and quartiles represented by boxplots. Panel B: To investigate participants’ flexibility in their metrical interpretation, delta $z$ scores were computed as the post-movement difference between the $z$ score associated with each group’s less culturally congruent metrical interpretation and their culturally congruent interpretation, shown separately for neural and behavioural responses. Specifically, this corresponds to the four-beat minus three-beat interpretation in European-enculturated participants, and vice versa for African-enculturated participants. Before movement, metre-related neural responses were larger in European- than African-enculturated participants, while behavioural responses showed a significant group × metrical interpretation interaction, driven by larger three-beat than four-beat responses in European-enculturated participants. After movement, flexibility did not differ significantly between groups for either neural or behavioural responses.
