## Supplementary material for "Plasticity in Musical Beat Processing Driven by Body Movement and Culture": Compression Effect Analyses

### Supplementary Information File 5: Compression Effect Analyses

#### Rationale

Due to the disparity in the number of metre-related frequencies between the two metrical interpretations (two vs. four metre-related frequencies in the three- and four-beat metre interpretations, respectively), the value of metre-related neural and behavioural responses constrained to different ranges between metre conditions. The maximum absolute value of the mean *z* score at metre-related frequencies is given by:

$$\sqrt{\frac{(N-1)(N-k)}{kN}}$$

where, $N$ is the total number of frequencies of interest and $k$ is the number of metre-related frequencies (Lenc et al., 2026). With $N = 10$, the registered frequency selection therefore yielded ranges from −1.90 to +1.90 for the three-beat interpretation ($k = 2$) and from −1.16 to +1.16 for the four-beat interpretation ($k = 4$). Similarly for the selection based on the learning cues (see Suppl. Info. File 4), the corresponding ranges were −1.45 to +1.45 for the three-beat interpretation ($k = 3$) and −1.90 to +1.90 for the four-beat interpretation ($k = 2$). To account for this compression effect, metre-related *z* scores were divided by their respective theoretical maximum, thereby constraining all condition-specific values to a common range of −1 to +1. To additionally account for differences in the stimulus as obtained after this normalisation (registered selection of metre-related frequencies: -0.19 for the three-beat metre condition and -0.32 for the four-beat metre condition; selection of metre-related frequencies based on the learning cues: -0.24 for the three-beat metre condition and -0.18 for the four-beat metre condition), the corresponding stimulus *z* score was subtracted from the all neural and behavioural *z* score values for each metrical interpretation. Detailed results accounting for the compression effect are shown for the preregistered analysis, as well as for the analysis based on the learning cues presented in Supplementary File 4.

#### Compression Effect for the Registered Analysis

##### *EEG Responses of African- and European-Enculturated Participants*

In Western-enculturated participants, the RM ANOVA showed no main effect of session, $F(1, 38) = .05$, $p = .827$, $\eta^2_p < .01$, but there was a significant main effect of movement condition, $F(1, 38) = 16.19$, $p < .001$, $\eta^2_p = .30$ with larger metre-related neural responses in the four-beat condition ($M = .32$, $SD = .17$) compared to the three-beat condition ($M = .13$, $SD = .18$, $d = 1.06 >$ SESOI). The session × movement condition interaction was nonsignificant, $F(1, 38) = .25$, $p = .617$, $\eta^2_p < .01$ (Fig. S5.1).

The main effect of movement condition likely reflects the selection of frequencies of interest, namely 1.25 and 3.75 Hz for the three-beat condition, and 0.83, 1.67, 3.33, and 4.17 Hz for the four-beat condition. Although the spectra were baseline-corrected, the neural responses still showed the characteristic 1/f profile of EEG activity. As a result, the inclusion of 0.83 Hz as a metre-related frequency in the four-beat condition, but as metre-unrelated in the three-beat condition, may have systematically increased metre-related neural responses in the four-beat condition. Additionally, the compression correction, which involved a larger rescaling factor for the three-beat than the four-beat condition, and the subtraction of the stimulus $z$ score, which was more negative in the four-beat than in the three-beat condition, appear to have accentuated this difference, yielding to a significant main effect of movement condition. Consistent with this interpretation, the main effect disappeared when metre-related frequencies were defined based on the learning cues, where 0.83 Hz is set as a metre-unrelated frequency in both conditions (Supplementary Information File 4). In African-enculturated participants, the RM ANOVA showed no significant main effect of session, $F(1, 38) < 0.01$, $p = .936$, $\eta^2_p < .01$, or movement condition, $F(1, 38) = 1.15$, $p = .291$, $\eta^2_p = .03$. The session × movement condition interaction was also non-significant, $F(1, 38) = 0.42$, $p = .521$, $\eta^2_p = .01$. These results were consistent with the preregistered analysis.

**Figure S5.1**

*Compression-Corrected Neural Responses for the Registered Analyses*

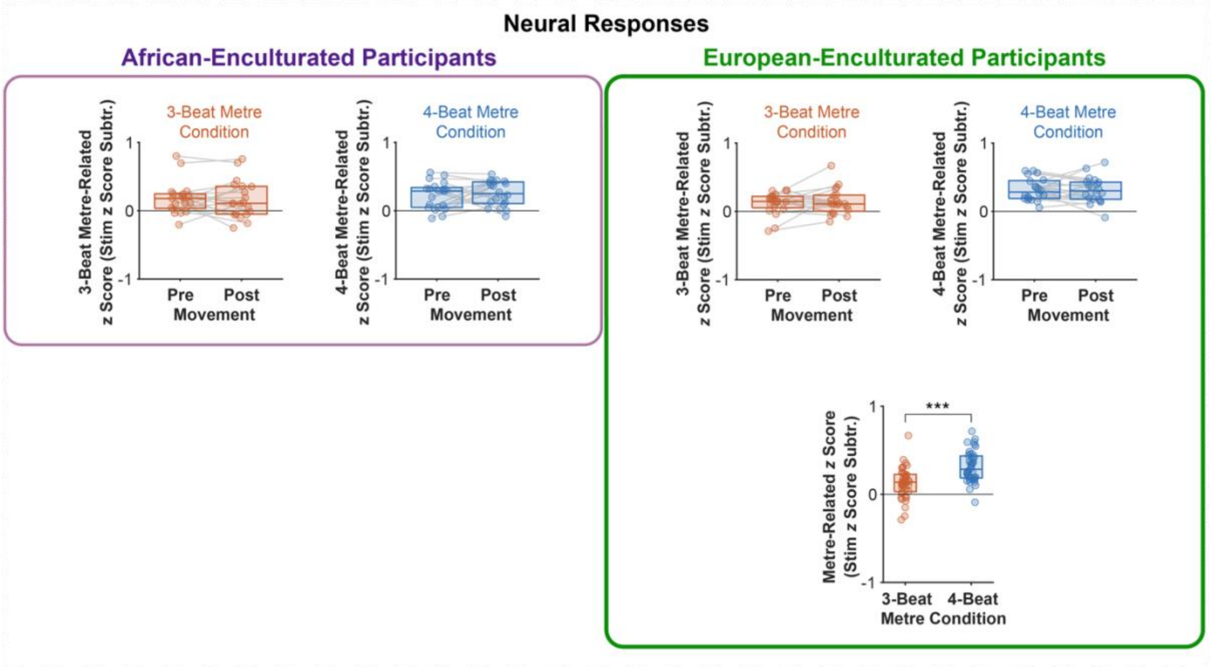



*Note.* Normalised, stimulus subtracted $z$ scores at metre-related frequencies (registered selection) across sessions and conditions. Individual values are shown as scatter points, with medians and quartiles represented by boxplots. In African-enculturated participants, metre-related neural responses did not differ significantly between sessions or movement conditions, and no interaction was observed. In European-enculturated participants, responses did not differ between sessions but were larger in the four-beat than three-beat condition, an effect likely related to the frequency selection and normalisation procedure. Data from African-enculturated participants are reproduced from Guérin et al., 2026, with permission.

##### *Behavioural Responses of African- and European-enculturated Participants*

In European-enculturated participants, the RM ANOVA showed no main effect of session, $F(1, 38) = 1.90$, $p = .176$, $\eta^2_p = .05$, nor of movement condition, $F(1, 38) = .17$ $p = .679$, $\eta^2_p < .01$. The session × movement condition interaction was also non-significant, $F(1, 38) = 1.58$, $p = .216$, $\eta^2_p = .04$ (Fig. S5.2). Similarly to the preregistered analyses, results indicated that amplitude of behavioural responses at metre frequencies were not enhanced after vs. before the movement session. In African-enculturated participants, the RM ANOVA showed a significant main effect of session, $F(1, 38) = 13.35$, $p < .001$, $\eta^2_p = .26$, with larger metre-related behavioural responses after ($M = 0.60$, $SD = 0.43$) than before the movement session ($M = 0.36$, $SD = 0.49$, $d = 0.58 >$ SESOI). A significant main effect of movement condition was also observed, $F(1, 38) = 7.51$, $p = .009$, with larger responses in the four-beat condition ($M = 0.65$, $SD = 0.43$) than in the three-beat condition ($M = 0.32$, $SD = 0.46$, $d = 0.74 >$ SESOI). The session × movement condition interaction was non-significant, $F(1, 38) = 0.05$, $p = .829$, $\eta^2_p < .01$. Overall, compression correction reproduced the post-movement enhancement observed in the preregistered analysis and additionally revealed larger responses in the culturally congruent four-beat condition.

**Figure S5.2**

*Compression-Corrected Behavioural Responses for the Registered Analyses*

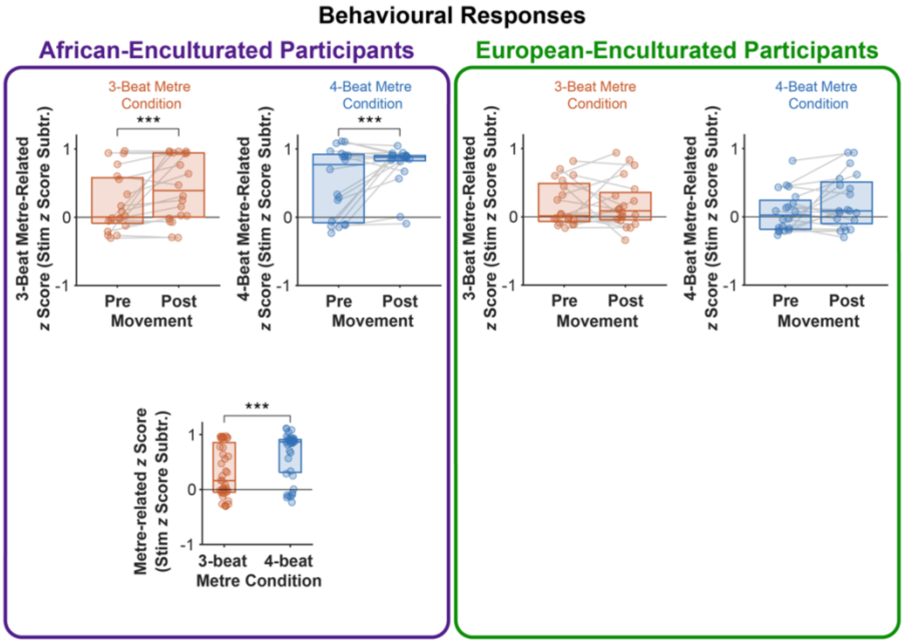

*Note.* Normalised, stimulus subtracted $z$ scores at metre-related frequencies (registered selection) across sessions and conditions. Individual values are shown as scatter points, with medians and quartiles represented by boxplots. $^{***}p < .001$. In African-enculturated participants, metre-related behavioural responses were larger after than before the body-movement session and in the four-beat than three-beat condition; no interaction was observed. In European-enculturated participants, no significant effects of session or movement condition, and no interaction, were observed. Data from African-enculturated participants are reproduced from Guérin et al., 2025, with permission.

##### ***Cross-cultural Analysis - Neural Responses in Pre-Movement Session***

The RM ANOVA showed a main effect of metrical interpretation, $F(1,78) = 8.99$, $p = .004$, $\eta^2_p = .10$, with larger four-beat (M = 0.24, SD = 0.21) than three-beat neural responses (M = 0.14, SD = 0.18, $d = 0.33$). However, the effect size (i.e., Cohen’s $d$) did not reach the smallest effect size of interest (SESOI = 0.47). There was no significant main effect of group, $F(1,78) = .06$, $p = .801$, $\eta^2_p < .01$, nor a group × metrical interpretation interaction, $F(1,78) = 1.61$, $p = .208$, $\eta^2_p = .02$ (Fig. S5.3). The $t$ test used to compare the prominence of the culturally congruent metrical interpretation across groups yielded a significant difference, $t(78) = 2.65$, $p = .010$, with larger four-beat metre-related $z$ scores in African-enculturated participants (M = 0.215, SD = 0.204) compared three-beat metre-related $z$ scores in Western-enculturated participants (M = 0.118, SD = 0.155, $d = .59$ > SESOI). Similarly to the observations in the *EEG Responses of Western-Enculturated Participants* section in the current supplementary file, the correction for the compression effect appears to favour the four-beat metre-related $z$ scores.

##### ***Cross-cultural Analysis - Behavioural Responses in Pre-Movement Session***

The RM ANOVA showed a main effect of group, $F(1,78) = 9.02$, $p = .004$, $\eta^2_p = .10$, with larger $\overline{z}_{\text{Clapping}}$ in African-enculturated participants (M = 0.31, SD = 0.50) than in Western-enculturated participants ($M = 0.19$, $SD = 0.34$, $d = 0.28$). However, the effect size (i.e., Cohen’s *d*) did not reach the smallest effect size of interest (SESOI = 0.47). There was no significant main effect of metrical interpretation, $F(1,78) = .36$, $p = .552$, $\eta^2_p < .01$, but there was a group × metrical interpretation interaction, $F(1,78) = 6.13$, $p = .015$, $\eta^2_p = .07$. Post-hoc pairwise comparisons were conducted to further examine this interaction, testing the effect of metrical interpretation separately within each group (Bonferroni-corrected). The difference between metrical interpretations was not significant in African-enculturated participants, $t(78) = 1.81$, $p = .078$, $d = .29$, nor in Western-enculturated participants, $t(78) = 1.77$, $p = .083$, $d = .28$ (Fig. S5.3). The *t* test used to compare the prominence of four-beat metre-related frequencies in African-enculturated participants and of three-beat metre-related frequencies in Western-enculturated participants yielded no significant difference, $t(78) = 1.20$, $p = .233$, $d = .27$. These results go in line with the original analysis.

##### ***Cross-cultural Analysis - Neural Responses in Post-Movement Session***

To compare the participants’ flexibility in their metrical interpretation following the body-movement session, an independent-samples *t* test conducted on the difference between each group’s least and most culturally congruent metrical interpretation showed a main effect of group, $t(38) = 2.73$, $p = .009$, with a larger difference between the two metrical interpretations in Western-enculturated participants ($M = 0.21$, $SD = 0.20$) than in African-enculturated participants ($M = -0.02$, $SD = 0.33$, $d = 0.86 >$ SESOI, Fig. S5.3). However, this effect was not observed in the preregistered analysis or in any of the other supplementary analyses. Its emergence appears to depend on the compression correction used in this supplementary analysis rather than reflecting a robust pattern across analytical approaches. Consequently, this result is not further considered.

##### ***Cross-cultural Analysis - Behavioural Responses in Post-Movement Session***

A similar independent-samples *t* test conducted on behavioural responses yielded no main effect of group, , $t(38) = 0.94$, $p = .351$, Cohen’s $d = 0.30$ (Fig. S5.3).

**Figure S5.3**

*Cross-Cultural Comparison Before and After the Body-Movement Session*

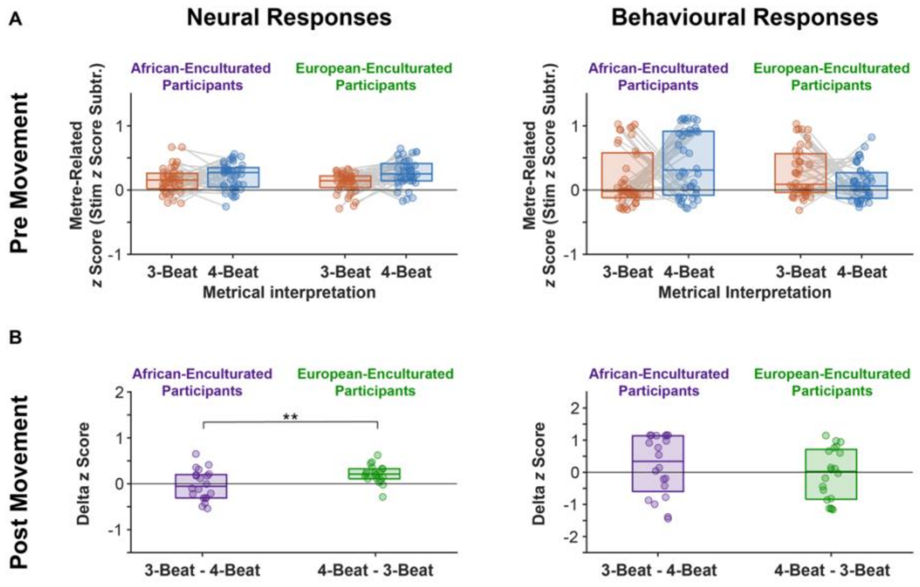



*Note.* Panel A: For each group, normalised *z* scores (with subtraction of the stimulus *z* scores) for each metrical interpretation in the pre-movement session, shown separately for neural and behavioural responses. Individual values are displayed as scatter points, with medians and quartiles represented by boxplots. Panel B: To investigate participants’ flexibility in their metrical interpretation, delta *z* scores were computed as the post-movement difference between the *z* score associated with each group’s less culturally congruent metrical interpretation and their culturally congruent interpretation, shown separately for neural and behavioural responses. Specifically, this corresponds to the normalised four-beat minus normalised three-beat interpretation in Western-enculturated participants, and vice versa for African-enculturated participants. Before movement, four-beat neural responses were larger in African-enculturated participants than three beat neural responses in European-enculturated participants. A behavioural group × metrical interpretation interaction was significant but the within-group pairwise differences were not. After movement, neural flexibility was larger in European-enculturated participants, but behavioural flexibility did not differ between groups.

### Compression Effect for the Supplementary Analyses Based on Learning Cues

#### *EEG Responses of African- and European-Enculturated Participants*

In European-enculturated participants, the RM ANOVA showed no significant main effect of session, $F(1, 38) = 5.32$, $p = .027$, $\eta^2_p = .12$, or movement condition, $F(1, 38) = .30$, $p = .585$, $\eta^2_p < .01$. The Session × Movement Condition interaction was also nonsignificant, $F(1, 38) = 1.24$, $p = .273$, $\eta^2_p = .03$. Consistently with the preregistered analyses, results indicated that amplitude of neural responses at metre frequencies were not enhanced after vs. before the movement session (Fig. S5.4). In African-enculturated participants, the RM ANOVA showed no significant main effect of session, $F(1, 38) = 0.73$, $p = .399$, $\eta^2p = .02$, or movement condition, $F(1, 38) = 1.34$, $p = .255$, $\eta^2p = .03$. The Session × Movement Condition interaction was also non-significant, $F(1, 38) = 0.24$, $p = .629$, $\eta^2p < .01$. These findings were consistent with both the preregistered and supplementary analyses.

**Figure S5.4**

*Compression-corrected Neural Responses for the Supplementary Analyses*

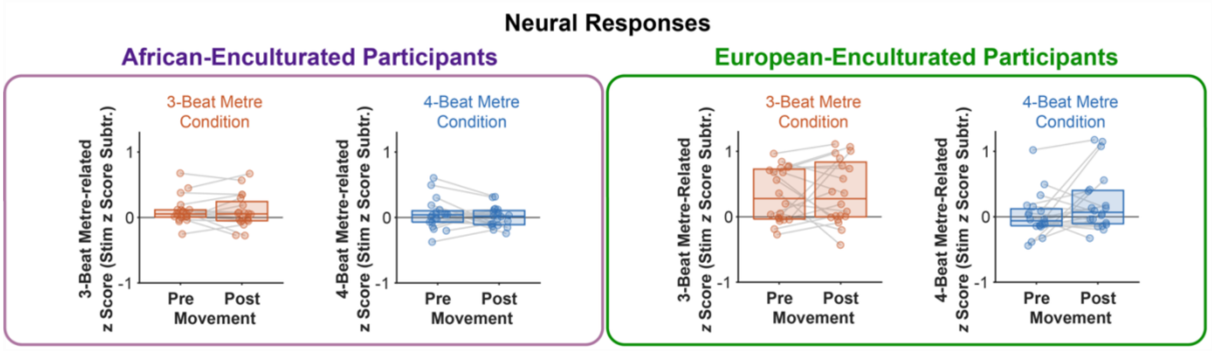



*Note.* Normalised, stimulus subtracted *z* scores at metre-related frequencies (selection based on the learning cues) across sessions and conditions. Individual values are shown as scatter points, with medians and quartiles represented by boxplots. For both groups metre-related neural responses did not differ significantly between sessions or movement conditions, and no Session × Movement Condition interaction was observed.

##### ***Behavioural Responses of Western-Enculturated Participants***

In line with the original analyses, the RM ANOVA in European-enculturated participants showed no significant main effect of session $F(1, 38) = 2.64$, $p = .112$, $\eta^2_p = .07$, or movement condition, $F(1, 38) = 4.66$, $p = .037$, $\eta^2_p = .11$. The session × movement condition interaction was also non-significant, $F(1, 38) = 1.29$, $p = .263$, $\eta^2_p = 03$ (Fig. S5.5). In African-enculturated participants, the RM ANOVA showed no significant main effect of session, $F(1, 38) = 5.39$, $p = .026$ (above predefined $\alpha$ set at .02), $\eta^2_p = .12$, or movement condition, $F(1, 38) = 2.06$, $p = .159$, $\eta^2_p = .05$. The session × movement condition interaction was also non-significant, $F(1, 38) = 0.65$, $p = .425$, $\eta^2_p = .02$.

**Figure S5.5**

*Compression-Corrected Behavioural Responses for the Supplementary Analyses*

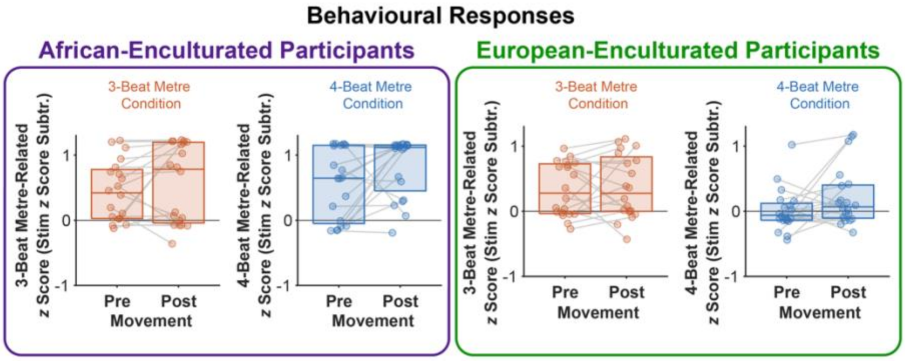


*Note.* Normalised, stimulus subtracted *z* scores at metre-related frequencies (selection based on the learning cues) across sessions and conditions. Individual values are shown as scatter points, with medians and quartiles represented by boxplots. Neither group showed significant effects of session or movement condition, or a session × movement condition interaction, although African-enculturated participants showed a trend toward larger behavioural responses after the movement session.

##### ***Cross-cultural Analysis - Neural Responses in Pre-Movement Session***

The RM ANOVA showed a main effect of group, $F(1,78) = 23.83$, $p < .001$, $\eta^2_p = .23$, with larger $\overline{z}_{\text{EEG}}$ in Western-enculturated participants (M = 0.05, SD = 0.18) than in African-enculturated participants (M = -0.04, SD = 0.14, $d = 0.56$ > SESOI). There was no significant main effect of metrical interpretation, $F(1,78) = 2.52$, $p = .117$, $\eta^2_p = .03$, nor a Group × Metrical Interpretation interaction, $F(1,78) = .09$, $p = .769$, $\eta^2_p < .01$ (Fig. S5.6). The *t* test used to compare the prominence of four-beat metre-related frequencies in African-enculturated participants and of three-beat metre-related frequencies in Western-enculturated participants yielded no significant difference, $t(78) = 1.10$, $p = .276$, *Cohen’s d* = .25.

Similarly to the results observed in the analysis based on the learning cues with no compression correction, the main effect of group observed here is likely due to the difference in signal to noise ratio observed across the two participants samples.

##### ***Cross-cultural Analysis - Behavioural Responses in Pre-Movement Session***

The RM ANOVA showed a main effect of group, $F(1,78) = 12.64$, $p < .001$, $\eta^2_p = .14$, with larger $\overline{z}_{\text{Clapping}}$ in African-enculturated participants (M = 0.39, SD = 0.49) than in Western-enculturated participants (M = 0.23, SD = 0.44, $d = 0.33$). However, the effect size (i.e., Cohen’s *d*) did not reach the smallest effect size of interest (SESOI = 0.47). There was no significant main effect of metrical interpretation, $F(1,78) = 2.89$, $p = .093$, $\eta^2_p = .03$, but there was a Group × Metrical Interpretation interaction, $F(1,78) = 7.41$, $p = .008$, $\eta^2_p = .09$. Post-hoc pairwise comparisons were conducted to further examine the Group × Metrical Interpretation interaction, testing the effect of metrical interpretation separately within each group (Bonferroni-corrected). The difference between metrical interpretations was not significant in African-enculturated participants, $t(78) = .63$, $p = .535$, $d = .10$, but was significant in Western-enculturated participants, $t(78) = 3.82$, $p < .001$, with larger three-beat ($M = 0.43$, $SD = 0.47$) than four-beat $\overline{z}_{\text{Clapping}}$ ($M = 0.03$, $SD = 0.31$, $d = .60$ > SESOI, Fig. S5.6).

The *t* test used to compare the prominence of four-beat metre-related frequencies in African-enculturated participants and of three-beat metre-related frequencies in Western-enculturated participants yielded no significant difference, $t(78) = .52$, $p = .603$, $d = .12$.

Overall, this pattern is consistent with the preregistered analysis (with and without correction for the compression effect) and with the significant Group × Metrical Interpretation interaction observed in the analysis based on the learning cues (Supplementary Information File 4). Together, these findings provide converging evidence for a preference toward the three-beat metrical interpretation in Western-enculturated participants.

##### ***Cross-cultural Analysis - Neural Responses in Post-Movement Session***

To compare the participants’ flexibility in their metrical interpretation following the body-movement session, an independent-samples *t* test conducted on the difference between each group’s least and most culturally congruent metrical interpretation showed a main effect of group, $t(38) = 0.36$, $p = .717$, Cohen’s $d = 0.12$, (Fig. S5.6), in line with the preregistered analysis.

##### ***Cross-cultural Analysis - Behavioural Responses in Post-Movement Session***

A similar independent-samples *t* test conducted on behavioural responses did not show a main effect of group, $t(38) = 0.36$, $p = .051$, Cohen’s $d = 0.63$ (Fig. S5.6).

**Figure S5.6**

*Cross-Cultural Comparison Before and After the Body-Movement Session*

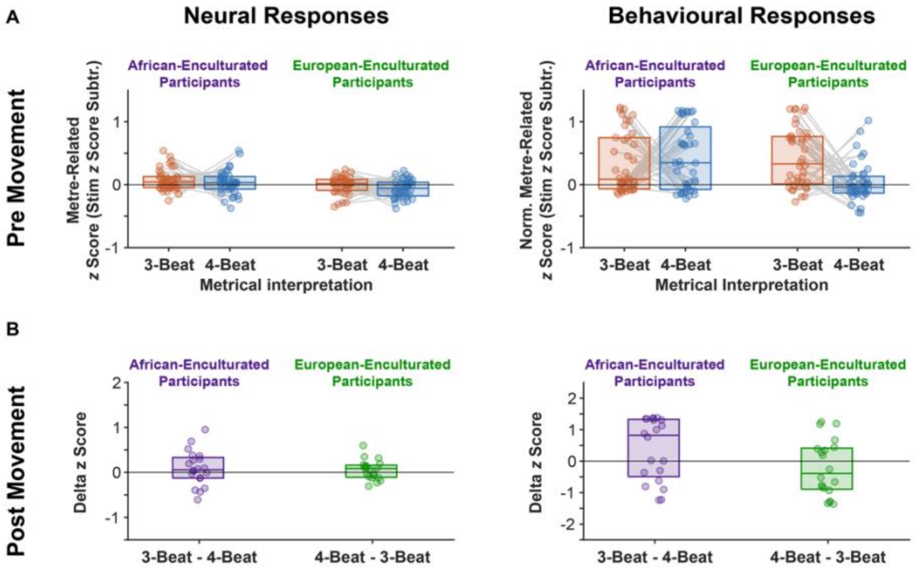



*Note.* Panel A: For each group, normalised *z* scores (with subtraction of the stimulus *z* scores) for each metrical interpretation in the pre-movement session, shown separately for neural and behavioural responses. Individual values are displayed as scatter points, with medians and quartiles represented by boxplots. Panel B: To investigate participants’ flexibility in their metrical interpretation, delta *z* scores were computed as the post-movement difference between the *z* score associated with each group’s less culturally congruent metrical interpretation and their culturally congruent interpretation, shown separately for neural and behavioural responses. Specifically, this corresponds to the normalised four-beat minus normalised three-beat interpretation in Western-enculturated participants, and vice versa for African-enculturated participants. Before movement, neural responses were overall larger in European- than African-enculturated participants. Behavioural responses showed a group × metrical interpretation interaction driven by larger three-beat than four-beat responses in European-enculturated participants. After movement, neural and behavioural flexibility did not differ between groups.
